# Impact of Trophectoderm Biopsy Techniques on Biopsy Quality, PGT-A Diagnostic Accuracy, and Blastocyst Developmental Competence

**DOI:** 10.64898/2026.12.10.772884

**Authors:** C. Janssens, E. Fernandez Gallardo, M. Tryfonos, M. Regin, C. M. Duong, A. Huyghebaert, P. Verdoodt, W. Broekaert, A. Van der Monde, H. Van de Velde, K. Sermon, N. De Munck

**Affiliations:** Vrije Universiteit Brussel; UZ Brussel; Charite Universitatsmedizin Berlin

## Abstract

**STUDY QUESTION:** How do different trophectoderm (TE) biopsy techniques affect the biopsy sample (cell number, early apoptosis, cell viability, diagnostic accuracy of PGT-A) and blastocyst viability (apoptosis, proliferation and mitosis)?

**SUMMARY ANSWER:** Although the biopsy technique applied (pull, laser-flick and cut-flick) does not influence the viability of the biopsy or accuracy of PGT-A diagnosis, it adversely affects the proliferation potential of the recovering blastocyst.

**WHAT IS KNOWN ALREADY:** TE biopsy is currently the standard technique to obtain a TE-sample for PGT. However, no in-depth studies have compared the effects of different biopsy techniques on both the biopsy quality and the blastocyst recovery.

**STUDY DESIGN, SIZE, DURATION:** This is a single-centre study performing TE biopsy and blastocyst analysis on 168 human vitrified blastocysts donated for research, of which 152 were biopsied and 16 were not biopsied. We performed a prospective study re-biopsying 89 vitrified blastocysts post-PGT-M, euploid (n=44), mosaic (n=1) and aneuploid (n=44), initially biopsied using pull or laser-flick. After warming and re-expansion, blastocysts were randomized to one of three second biopsy techniques. Six blastocysts were excluded, while the remaining blastocysts were analysed (pull n=25, laser-flick n=30; cut-flick n=28). Additionally, 63 non-biopsied, vitrified blastocysts were randomised to undergo a first biopsy using one of the three techniques. Six blastocysts were excluded, leaving 57 for analysis (pull n=20, laser-flick n=16, cut-flick n=21). All TE biopsies were evaluated for cell number, early apoptosis, cell viability and PGT-A outcome. Blastocyst recovery was assessed on single biopsied, double biopsied and non-biopsied vitrified control blastocysts. Blastocysts were allocated to 2-hour and overnight (18-hour) recovery post-biopsy or post-warming (for the control). Following exclusions due to unequal sample size and staining/live-imaging issues, 47 single biopsied, 18 double biopsied and 16 control blastocysts were included for the analysis of apoptosis, proliferation or mitotic errors. Apoptosis (2-hour and overnight) was analysed on 41 single-biopsied blastocysts (pull n=17, laser-flick n=12, cut-flick n=14), 18 double-biopsied blastocysts (pull n=6, laser-flick n=6, cut-flick n=6) and 12 control blastocysts. Proliferation was analysed on single-biopsied blastocysts (pull n=17, laser-flick n= 12, cut-flick n=14) and 12 control blastocysts. Additionally, mitotic errors were assessed after overnight imaging (pull n=3, laser-flick n=2, cut-flick n=1, control n=4) or budding-analysis in single-biopsied (pull n=6, laser-flick n=6, cut-flick n=6), double-biopsied (pull n=6, laser-flick n=6, cut-flick n=6) and control blastocysts (n=12). In the present study, we conducted an in-depth evaluation of three different TE biopsy methods, laser-assisted pull, laser-assisted flick and laser-free cut-flick, to assess their impact on TE biopsy quality, PGT-A outcome and blastocyst recovery.

**PARTICIPANTS/MATERIALS, SETTING, METHODS:** The biopsies were stained with NucBlue for cell counting, Casp3/7 for early apoptosis analysis and Propidium Iodide (PI) to assess cell viability. After live-imaging with confocal microscopy, biopsies were processed for comprehensive chromosome analysis (CCA) using low coverage sequencing. Blastocysts were immunolabelled for Ki67 and Casp3/7 to evaluate proliferation and apoptosis, respectively. SPY555-DNA live imaging tracked mitosis in the recovering blastocyst post TE biopsy. Results are presented as median [IQR]. Approval from the local ethical committee and the federal committee for research on embryos were obtained.

**MAIN RESULTS AND THE ROLE OF CHANCE:** The median number of nuclei per biopsy sample collected was 8 for all three biopsy techniques. The collected number of TE cells ranged from 3-20 cells for pull biopsies, 4-17 cells for laser-flick biopsies and 4-17 cells for cut-flick biopsies (p>0.05). Biopsy samples contained a median of 75.00% (pull), 83.33% (laser-flick) and 85.71% (cut-flick) apoptotic cells (p>0.05). Cut-flick biopsy samples exhibited significantly more non-viable PI+ cells (80.00%) compared to pull biopsy samples (71.43%, p=0.02). A higher number of nuclei in laser-flick biopsy samples was significantly correlated with lower percentages of apoptosis (p=0.04) and lower percentages of non-viable cells (p=0.0087). The number of laser pulses administered for pull and laser-flick biopsies did not affect apoptosis or cell viability in the samples. None of the applied biopsy methods influenced the biopsy sample quality for CCA or diagnostic outcome for PGT-A. Similarly, the QC value for CCA was not affected by cell number, proportion of apoptotic or non-viable cells in the biopsy sample, number of laser pulses administered during biopsy or TE quality as determined by Gardner score. We report a 97.14% amplification success rate and an 87.38% sequencing success rate. Overall, we identified 100% concordance between the first and second trophectoderm biopsy in terms of euploid-aneuploid diagnosis. Across all three biopsy techniques, the level of apoptotic cells quantified in biopsied blastocysts (pull 3.82%, laser-flick 1.77% and cut-flick 3.70) was comparable to the low level identified in non-biopsied blastocysts (2.67%, p>0.05). We demonstrated that proliferation was significantly reduced in blastocysts biopsied by pull (92.91%, p=0.03) and cut-flick (92.59%, p=0.01) techniques compared to non-biopsied blastocysts (98.10%). The number of cells biopsied or the number of laser pulses applied did not impact apoptosis or proliferation in the blastocysts. Through live imaging, we deduced that abnormal mitotic events, including tripolar spindle cell division, DNA bridging, DNA budding and micronucleus formation, are likely not associated to TE biopsy as these events occurred in comparable frequencies in both biopsied and non-biopsied blastocysts. Lastly, double-biopsied blastocysts showed significantly increased apoptosis (6.28%) compared to both single-biopsied (3.70%, p= 0.002) and non-biopsied blastocysts (2.50%, p=0.003).

**LARGE SCALE DATA:** 10.5281/zenodo.23563260

**LIMITATIONS, REASONS FOR CAUTION:** This is a single-centre study. All blastocysts used in this project were donated for research after vitrification. A potential impact of vitrification of the blastocysts used in this study on our data cannot be ruled out. Since all blastocysts were fixed for further analysis, the potential impact of different TE biopsy techniques on implantation and pregnancy outcome was not assessed.

**WIDER IMPLICATIONS OF THE FINDINGS:** Although different TE biopsy techniques do not affect PGT-A diagnostic outcomes nor the frequency of mitotic errors, laser-flick appeared to be the least harmful technique leaving the blastocysts with the lowest rate of apoptotic cells and highest rate of proliferative cells after biopsy. Pull and cut-flick however significantly reduced proliferative cells, and double-biopsy caused the highest increase in apoptotic cells. These findings highlight the importance of further research into the safety and clinical consequences of TE biopsy.

**FUNDING:** This research was funded by Wetenschappellijk Fonds Willy Gepts (WFWG23-09, UZ Brussel, to Neelke De Munck and WFWG142, UZ Brussel, to Hilde Van de Velde) and Methusalem Grant (OZRMETH9, VUB) to Karen Sermon and Claudia Spits. Charlotte Janssens held a grant from Fonds Wetenschappelijk Onderzoek Vlaanderen (FWOTM1140).

**DISCLOSURES:** The authors have nothing to disclose regarding this study.

**Lay summary:** In this study we investigated whether removing a small number of outer cells destined to become the placenta from a 5-day old human embryo affects genetic testing results and embryo development. The removal of these cells is called a trophectoderm biopsy and is currently used in IVF clinics to identify genetic abnormalities in the embryo. We compared three different biopsy techniques and found that the quality of the samples obtained and the genetic results on these samples were comparable. However, some biopsy techniques reduced the capacity of the embryos to show further divisions. We also determined more cell death in embryos that were biopsied twice. Importantly, we confirmed that trophectoderm biopsy does not induce abnormal cell divisions. Overall, these findings highlight the need for further research into the safety of trophectoderm biopsy and its impact on embryo development.

## Introduction

Trophectoderm (TE) biopsy is an invasive technique applied in medically assisted reproduction (MAR) to obtain cells from blastocysts 5-7 days post-insemination (dpi) for preimplantation genetic testing (PGT). It involves the collection of a limited number (5-10) of TE cells by micromanipulation, while leaving the inner cell mass (ICM) intact. The DNA of the collected cells is then amplified and analysed for chromosomal aneuploidies (PGT-A), monogenic disorders (PGT-M) and/or structural rearrangements (PGT-SR). Although trophectoderm (TE) biopsy was first documented in 1990, TE biopsies replaced cleavage stage or polar body biopsies only 20 years later (Dokras et al., 1990; Handyside et al., 1989; Scott et al., 2013). According to the most recent ESHRE PGT consortium data, TE biopsy accounts for approximately 98% of all biopsies performed for PGT (Spinella et al., 2023). TE biopsies require zona pellucida (ZP) breaching followed by removal of cells. Both blastomere and TE biopsy require removal of embryonic cells to allow genetic testing. The percentage of embryonic mass being retrieved is significantly lower in TE biopsies (5 TE cells out of 100-200 embryonic cells, ∼ 5.0-10%) compared to cleavage stage biopsies (1/8 blastomeres ∼ 12.5%) making TE biopsy less invasive than cleavage stage biopsy, also shown by the higher implantation potential of TE biopsied blastocysts (Scott et al., 2013). Over the years, a variety of methods have been established to obtain TE biopsies. The first variable in the procedure is the technique for ZP opening, which can be achieved by Acidic Tyrode’s treatment, mechanical opening or laser-assisted micromanipulation (Dokras et al., 1990; Germond et al., 1995; Handyside et al., 1989; Veiga et al., 1997). The latter has become the golden standard as it uses a precision laser system providing more control, both in space and intensity, and is therefore less aggressive, more targeted and faster compared to acidic or mechanical opening. Breaching of the ZP and the actual TE biopsy may be carried out on consecutive days or simultaneously on the same day. When consecutive, ZP opening is usually performed on 3-4 dpi followed by TE biopsy preferably after herniation at the blastocyst stage (McArthur et al., 2005a). Alternatively, ZP opening can be postponed until the day of the biopsy (5-7 dpi) when the ICM is clearly visible, permitting TE biopsy immediately after ZP opening or within 1-4 hours after herniation (Capalbo et al., 2014). Several approaches exist to remove TE cells from the blastocyst including laser-assisted pull, laser-assisted flick and more recently laser-free cut-flick. Laser-assisted pull, considered the standard method for many years, applies an average of 3-5 laser pulses directed at the tight junctions between TE cells to reduce damage to both blastocyst and TE biopsy while the biopsy pipette exerts a pulling motion. If required, additional laser pulses can be applied while the pulling motion is ongoing. Laser-assisted flick will first aspirate 5-10 cells in the biopsy pipette followed by 2-3 laser pulses on the breaking point between blastocyst and biopsy pipette, after which the biopsy pipette is flicked against the holding pipette to release the TE cells (Capalbo et al., 2014; McArthur et al., 2005b). Laser-assisted flick accounts for 80% of the biopsies at Brussels IVF (De Vos & De Munck, 2025). The method of biopsy is often selected based on a combination of the operator’s preference, whether it is a fresh or vitrified blastocyst, the blastocyst morphology and/or rigidity of the TE cells. Lastly, laser-free cut-flick is a novel method that was recently introduced, employing an innovative, specially designed holding pipette with a sharp edge allowing a mechanical, laser-free cutting of the TE cells from the remaining blastocyst, thereby eliminating the potential risk of thermal damage to both the blastocyst and TE biopsy (A. Victor et al., 2018). The accompanying aspiration pipette has a narrow midsection to allow standardized TE biopsy size and to prevent sample loss during flicking (Xue et al., 2023). According to ESHRE Good Practice Recommendations on biopsy, the optimal TE biopsy should consist of 5-10 TE cells to provide accurate molecular diagnosis and minimise the risk of decreased implantation and live birth rates (Capalbo et al., 2016; Kokkali et al., 2020). Neal and colleagues estimated the ideal number of cells per biopsy sample to be 7-8 cells and observed that samples containing high relative DNA content, estimated to be 20 cells, were associated with lower live birth rates after single embryo transfer (Neal et al., 2017). Further, it was reported that moderate and poor-quality TE (Gardner score B-C), rather than number of cells per biopsy sample, had a negative impact on diagnostic outcome and implantation (Kuo et al., 2023; Zhang et al., 2016). Although diagnostic failure is low (2-13% depending on the centre), blastocyst warming followed by a second round of TE biopsy and vitrification can be performed after an inconclusive diagnostic outcome from the initial TE biopsy (Cimadomo et al., 2018; Li Piani et al., 2025; Nohales et al., 2023; Spinella et al., 2023). However, both double vitrification and/or double biopsy have been shown to negatively affect clinical pregnancy and live birth rate and increase the miscarriage rate, thus emphasising the need for careful clinical judgement and thorough patient counselling when considering re-biopsy (Aluko et al., 2021; Bickendorf et al., 2024; Bradley et al., 2017; De Rycke et al., 2022; De Vos et al., 2020; Li Piani et al., 2025; Nohales et al., 2023; Vanderhoff et al., 2024).

TE biopsy has been reported to increase nuclear budding and DNA shedding, with the potential for DNA loss into the cytoplasm (Domingo-Muelas et al., 2023). Nuclear envelope budding is a naturally occurring transport process in eukaryotes that is increased under cellular stress (Panagaki et al., 2021). The formation of nuclear buds resulting from nuclear envelope rupture has been observed during cancer cell migration (Denais et al., 2016). Domingo-Muelas and colleagues proposed that mosaic aneuploidies in human embryos may not only originate from mitotic errors but also from DNA shedding. These authors proposed that the (bio)mechanical stress caused by blastocyst expansion/collapse or TE biopsy might be responsible for the observed DNA budding in human blastocysts and consequently chromosomal mosaicism.

Despite decades of research on PGT, a comprehensive comparative analysis of the technical performance, diagnostic outcome and post-biopsy blastocyst recovery associated with the different TE biopsy techniques remains lacking. In the present study, we conducted an in-depth evaluation of three different TE biopsy methods, laser-assisted pull, laser-assisted flick and laser-free cut-flick, to assess their impact on biopsy quality, PGT-A outcome and blastocyst recovery.

## Material and methods

### Ethical approval

All experiments were approved by the Local Committee for Medical Ethics of the UZ Brussel (B.U.N. 143201628722) and the Federal Committee for Medical and Scientific research on Human Embryos (AdV091).

### Embryo source

All embryos used in this study were donated for research after written informed consent from patients that underwent ICSI with or without PGT at Brussels IVF. Aneuploid and mosaic embryos were not transferable after PGT-A or affected for PGT-M. Euploid embryos were not transferable after an affected PGT-M diagnosis. Non-biopsied embryos were available for research after the legal storage term of 5 years.

### Human embryo warming, biopsy and culture

All biopsies were performed by three very experienced operators. Each experiment consisted of warming six blastocysts, allocating two blastocysts to each biopsy technique. Each experiment of six blastocysts was performed by a single operator, to exclude operator variability between techniques. Blastocysts were warmed with a long warming protocol including 1 min Thawing Solution at 37°C, 1 min Thawing Solution at room temperature, 2 x 2 min Dilutions solution at room temperature and 3 min Washing Solution at room temperature (Vit Kit Warm NX, Fujifilm, Cat. No. 90183). After warming, blastocysts were cultured in individual 25 µl droplets of Blastocyst medium (Origio® Sequential Blast, CooperSurgical, Cat. No. 83060010M), pre-equilibrated overnight at 37°C in 5% O2 and 6% CO2. Blastocysts that had not been biopsied before were collapsed prior to vitrification and subjected to ZP breaching post-warming. Blastocysts were immediately scored for survival and re-evaluated 4 hours later for re-expansion and decision for TE biopsy. Blastocysts were assigned for TE biopsy if the blastocyst re-expanded and showed Gardner and Schoolcraft score of at least CB for ICM and TE (Gardner & Schoolcraft, 1999).

TE biopsy was performed in 10 µl droplets of HEPES buffered medium (HEPES-HSA 5% QUINN’S Advantage medium with HSA, Origio®, Cat. No. ART-1024M) under oil (Ovoil, Vitrolife, Cat. No. 10029) using a Nikon inverted microscope equipped with a Saturn Laser. For each blastocyst, the applied biopsy technique was allocated in advance. For pull and laser-flick, a holding pipette (Vitrolife, Cat.no. 15305) and biopsy micropipette (Origio, Cooper Surgical, Cat. No. MBB-FP-SM-30) were used. Cut-flick biopsies were performed using a holding pipette (Flickmate Biopsy Holding Pipette, Dewin, Cat. No. 9217-30-7) and a biopsy pipette (BXGuard™, Dewin, Cat. No. 9222-30-7). Supplementary videos are available for pull (Video S2), laser-flick (Video S3) and cut-flick (Video S4).

Following items were registered at the time of biopsy: blastocyst score, operator, expected number of TE cells taken, number of laser shots, laser intensity, workstation and if the operator was confident in applying the allocated technique on that particular blastocyst. After TE biopsy, the TE biopsy sample was left in HEPES-HSA while the remaining blastocyst was transferred to Blastocyst medium; both were then transferred to the research lab for further analysis.

### Experiment 1: Double biopsied blastocysts

We warmed euploid (n=44), mosaic (n=1) and aneuploid (n=44) vitrified human blastocysts post-PGT (5 dpi). The initial TE biopsies had been performed after ZP opening on 4 dpi either by pull or laser-flick. Blastocysts were left to recover for a minimum of 4 hours in Blastocyst medium prior to undergoing a second TE biopsy which was obtained either by pull (n=25), laser-flick (n=30) or cut-flick (n=28), each time at a different site from the initial biopsy. TE biopsy samples from each group were fixed and analysed for the number of nuclei (Hoechst 33342), early apoptosis (Casp3/7), cell viability (Propidium Iodide) and genomic composition by CCA (Figure 1A). A subset of recovering blastocysts (n=18) was also analysed for apoptosis (Casp3/7) (Figure 5J) and DNA budding (Hoechst 33342).

**Figure 1.**
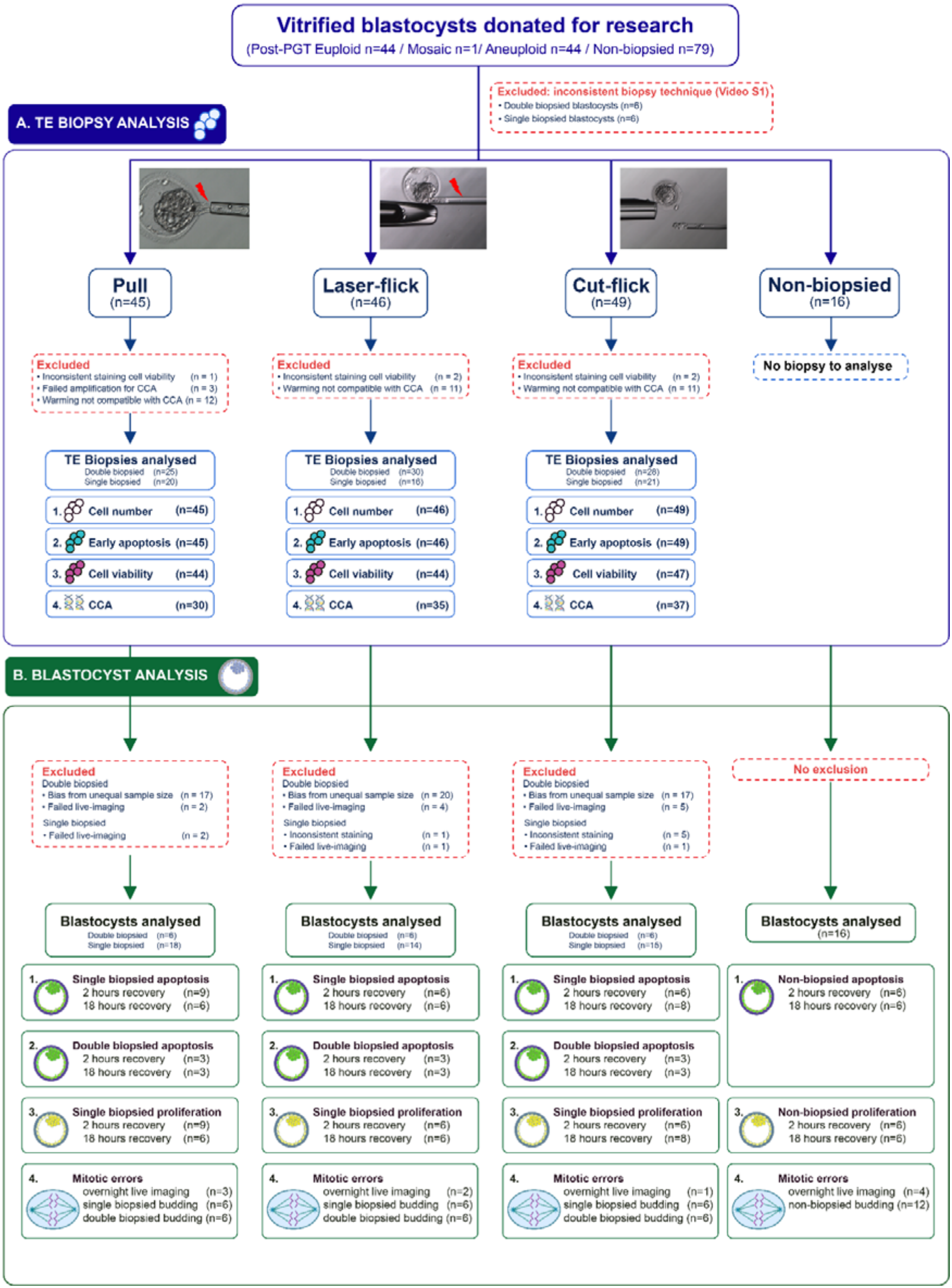
Experimental workflow and reason for exclusion: **(A)** flow chart with reasons for exclusion regarding TE biopsy sample analysis. From the initial 168 blastocysts warmed for this study, 12 blastocysts (6 double-biopsied and 6 single-biopsied) were excluded for all analysis as the biopsy technique could not be performed as established during randomization. For example: a blastocyst was attributed to pull biopsy but after several laser pulses and pulling, the operator switched to laser-flick as the biopsy would not detach (Supplementary video S1). Biopsy samples were excluded for cell viability analysis if there were inconsistencies with live stainings for PI (n = 5) or excluded for CCA (n=3) because of failed amplification. Several biopsy samples (n=34) were excluded for CCA analysis as the blastocysts were warmed with an in-house prepared thawing solution which appeared to not be compatible with CCA. **(B)** flow chart with reason for exclusion regarding remaining blastocyst analysis. We randomly excluded double-biopsied blastocysts to prevent sample size bias (n=54). Some blastocysts were excluded because of failed live imaging post-biopsy (n=15) or failed immunostaining (n=6).

### Experiment 2: Single biopsied and control blastocyst

We warmed vitrified human blastocysts (5 dpi, n=63) and immediately created a laser-assisted opening in the ZP using a Saturn Laser (Cooper Surgical). Blastocysts were left to recover for a minimum of 4 hours in Blastocyst medium prior to undergoing a first TE biopsy which was obtained either by pull (n=20), laser-flick (n=16) or cut-flick (n=21). After biopsy, blastocysts were left to recover for 2 hours (n=21) or 18 hours (n= 20) and used for apoptosis analysis (Casp3/7, live staining), proliferation analysis (Ki67, fixed staining) and DNA budding (Hoechst 33342, fixed staining) or used for overnight live imaging (n= 6) to detect mitotic errors (SPY555-DNA). We additionally warmed vitrified human blastocyst (5 dpi, n=16) which were not biopsied as control and either analysed for apoptosis, proliferation and DNA budding (n=12) or live imaged to study mitotic errors (n=4).

### Biopsy live imaging

Biopsies were transferred to a HEPES droplet with NucBlue™ Live ReadyProbes™ (Hoechst33342) (50 µL/ml, Invitrogen™, cat. No. R37605), Casp3/7 (1:400 dilution, Invitrogen™, Cat. No. C10423.) and Propidium Iodide (PI, 1: 10 000 dilution, Invitrogen™, Cat. No. A10788) and incubated for 15 min at 37°C prior to live imaging. Z-stack images were generated using a Zeiss LSM800 confocal microscope fitted with an incubator at 37°C in 5% O_2_ and 6% CO_2_ (1 z-stack= 1µm).

### Biopsy sample tubing

Following live imaging and under sterile conditions, TE biopsies were transferred to a 5 µL droplet of PBS (PBS pH 7.04 1X, Gibco Cat. No. 10010023) supplemented with 4 mg/ml BSA (Bovine Serum Albumin, Sigma-Aldrich, Cat. No. A7906) using a mouth pipette. Next, the samples were transferred to two additional washing droplets of 5 µL PBS with 2 mg/ml BSA prior to tubing in 2 µL sterile PBS. Samples were stored at -80°C until sequencing for PGT-A.

### Whole genome amplification, library preparation and sequencing

TE biopsies comprising multiple cells were processed at the Centre of Medical Genetics, UZ Brussels. Whole genome amplification (WGA) of TE DNA was performed using the SurePlex amplification system (Illumina, Cambridge, UK) according to the manufacturer’s instructions. WGA product was fragmented and prepared for sequencing using the KAPA HyperPlus kit (Roche, Switzerland). Libraries were sequenced on an Illumina NovaSeq platform (Illumina, Cambridge, UK) using single-end reads up to 51 bp in length, with a target of >3 × 10^6^ mapped reads per sample. Resulting low-coverage whole genome sequencing depth ranged from ∼0.05–0.5×.

### Data processing and copy number analysis

Sequencing data were analysed using an in-house interpretation pipeline, enabling genome-wide assessment of all 22 autosomes and the X and Y chromosomes with an effective resolution of 5 Mb. Firstly, sequencing reads were mapped to the human reference genome, then, reads were counted in small genomic bins of 50 kb and GC-normalized using a Loess correction. Read counts in 1 Mb bins (i.e. 20×50 kb bins) were compared to an internal reference set of embryos to estimate relative copy numbers by calculating log2-ratio values and Z-scores per bin. Samples failing to meet the mapped-read threshold (>3×10^6^ mapped reads) and standard deviation (CCA QC) >0.125 are classified as “no diagnosis” for clinical application. However, for the research purpose, we classified samples with QC >0.125 as euploid or aneuploid if no sequencing bias was present.

### Copy-number interpretation and diagnosis

Chromosomal or segmental copy-number status and degree of mosaicism were estimated using log2-ratio thresholds: euploid was defined as log2-ratio between −0.193 and 0.170 (mosaicism <25%), mosaic was defined as log2-ratio between 0.170 and 0.459 for duplications or between −0.678 and −0.193 for deletions (mosaicism 25%-<75%), and full aneuploidy was defined as log2-ratio >0.459 for duplications or <−0.678 for deletions (mosaicism ≥75% %).

### Whole genome amplification, SNP array and copy-number interpretation in PGT-M embryos

TE biopsies for PGT-M were processed for WGA and SNP array according to the Karyomapping workflow (Vitrolife) following manufacturer’s instructions. Genome-wide copy number (PGT-A) was determined from SNP data using APCAD, an in-house developed algorithm that uses log2-ratio, BAF and categorized BAF to determine mitotic/meiotic and maternal/paternal origin as well as degree of mosaicism of abnormalities with a resolution <5Mb depending on the SNPs allocation in the genomic region (Verdyck et al., 2022, 2025). Euploid blastocysts used in this study were affected for a monogenic disorder in the first biopsy.

### Discordance definition

Euploid-aneuploid discordance is defined as differences in meiotic aneuploidies involving distinct chromosomes between two samples. Mosaic-aneuploid discordance refers exclusively to differences in mosaicism between samples classified as mosaic and aneuploid, whereas mosaic-euploid discordance is interpreted as difference in mosaicism between mosaic and euploid samples.

### Blastocyst overnight live imaging

After a recovery period of 2 hours to allow re-expansion from the biopsy procedure, or 2 hours post-warming for the control group, blastocysts were live stained with SPY555-DNA (Spirochrome) by incubating for 1 hour at 1:1000 dilution in a 50 µl droplet of Blastocysts medium. Next, the blastocysts were transferred to a Blastocyst medium droplet containing SPY555-DNA in 1:10 000 on a glass bottom µ-dish (Ibidi, Cat. No. 81156) covered with oil. Z-stack images were generated every 15 minutes in 5% O_2_ and 6% CO_2_ conditions using a Zeiss LSM800 confocal microscope (1 z-stack= 1µm) fitted with an incubator.

### Blastocyst immunocytochemistry

Following TE biopsy or warming (for the control blastocysts), the remaining blastocysts were divided for 2 hours recovery or 18 hours recovery and subsequently immunolabelled to analyse apoptosis (live staining) and proliferation (after fixation). Blastocysts were live stained with Casp3/7 (1:400 dilution, Invitrogen™, Cat. No. C10423) for 30 minutes (1:400 in OR2 embryo culture medium) prior to fixation in PBS 4% PFA for 10 minutes. Blastocysts were then washed in PBS 2%BSA (Phosphate Buffered Saline, pH 7.4, Gibco, Cat. No.10010023; Bovine Serum Albumin) for 3×10 min at room temperature (RT) and permeabilized for 20 min in PBS 0.1% Triton-X (Sigma-Aldrich, X100-100ML). After another washing step of 3×10 min at RT, blocking was performed for 1h at RT in PBS 2%BSA 10%FBS (Sigma-Aldrich, Cat. No. 12103C, Fetal Bovine Serum). Primary antibody incubations (anti-Ki67,1/200 dilution, Cell Signaling Technologies, Cat. No. 9129) in PBS 2%BSA 10% FBS occurred overnight at 4°C. The next day, blastocysts were washed in PBS 2%BSA for 3×10 min at room temperature followed by secondary antibody incubation (Alexa Fluor 647 donkey anti-rabbit, 1/200 dilution, Cat. No. A31573) for 2 hours in PBS 2%BSA. Blastocysts were washed again in PBS 2%BSA for 3×10 min and then incubated with Hoechst (1/1000, Invitrogen, Cat. No. H3570) for 30 min. Blastocysts were imaged using a Zeiss LSM800 confocal microscope (1 Z-stack= 1µm).

### Exclusion

From the initial 168 blastocysts warmed for this study, 12 blastocysts (6 double-biopsied and 6 single-biopsied) were excluded for all analysis as the biopsy technique could not be performed as established during randomization. For example: a blastocyst was attributed to pull biopsy but after several laser pulses and pulling, the operator switched to laser-flick as the biopsy would not detach (Supplementary video S1). Biopsy samples were excluded for cell viability analysis if there were inconsistencies with live stainings for PI (n = 5) or excluded for CCA (n=3) because of failed amplification. Several biopsy samples (n=34) were excluded for CCA analysis as the blastocysts were warmed with an in-house prepared thawing solution which appeared to not be compatible with CCA. We randomly excluded double-biopsied blastocysts to prevent sample size bias (n=54). Some blastocysts were excluded because of failed live imaging post-biopsy (n=15) or failed immunostaining (n=6).

### Cell counting and statistics

Image analysis and cells counting were performed both with Zeiss Zen Lite version 3.7 and Arivis Pro version 4.5 using Cellpose Cyto2 as well as manually. Details on the type of statistical tests and p-values are listed in detail in all figure legends. We used GraphPad Prism 10.6.1 for statistical analysis.

## Data availability

Imaging data shown in this study and associated quantitative measurements are publicly available through the Zenodo repository (doi). Raw imaging data (.czi files) and genomic data derived from human blastocysts will only be available upon request, subjected to data-sharing restrictions.

## Funding

This research was funded by Wetenschappellijk Fonds Willy Gepts (WFWG23-09, UZ Brussel, to Neelke De Munck and WFWG142, UZ Brussel, to Hilde Van de Velde) and Methusalem Grant (OZRMETH9, VUB) to Karen Sermon and Claudia Spits. Charlotte Janssens held a grant from Fonds Wetenschappelijk Onderzoek Vlaanderen (FWOTM1140).

## Results

### Live imaging of TE biopsies revealed that different techniques do not affect cell number, apoptosis or cell viability

#### Cell number

We first assessed the effect of the three different TE biopsy techniques on the biopsy sample itself, specifically evaluating biopsy size, as well as the extent of early apoptosis and cell viability in the TE biopsy. To do so, we used 152 vitrified-warmed blastocysts of which 89 (Experiment 1, see Methods) had previously been diagnosed during a fresh PGT cycle with TE biopsy: euploid (n=44), mosaic (n=1) and aneuploid (n=44), and of which 63 (Experiment 2, see Methods) did not previously undergo biopsy (Figure 1A). After warming and re-expansion, blastocysts were arbitrarily allocated while ensuring balanced operator representation across groups to (re-)biopsy by either pull, laser-flick or cut-flick. Immediately after TE biopsy, the samples were transferred for 15-30 min to HEPES droplets containing live dyes staining for DNA (NucBlue), apoptosis (Casp3/7) and cell viability (propidium iodide; PI), and were afterwards live imaged with confocal microscopy (Figure 2A). We considered the effect of operator variability at biopsy for all tested parameters. Since no relevant differences were observed (Suppl. Figure S1A-D, Figure S1F-G), the results of all three operators were grouped together. We excluded 12 biopsy samples prior to analysis due to inconsistencies in the biopsy technique. We counted DNA-containing cells per biopsy sample to determine the exact number of nuclei per TE biopsy. The median number of cells per biopsy sample was 8.00 [range 3-20] following the pull technique, 8.00 [2-17] for laser-flick and 8.00 [4-17] for cut-flick. Overall, the number of nuclei per sample was similar across techniques and no significant differences were observed (Figure 2B).

**Figure 2.**
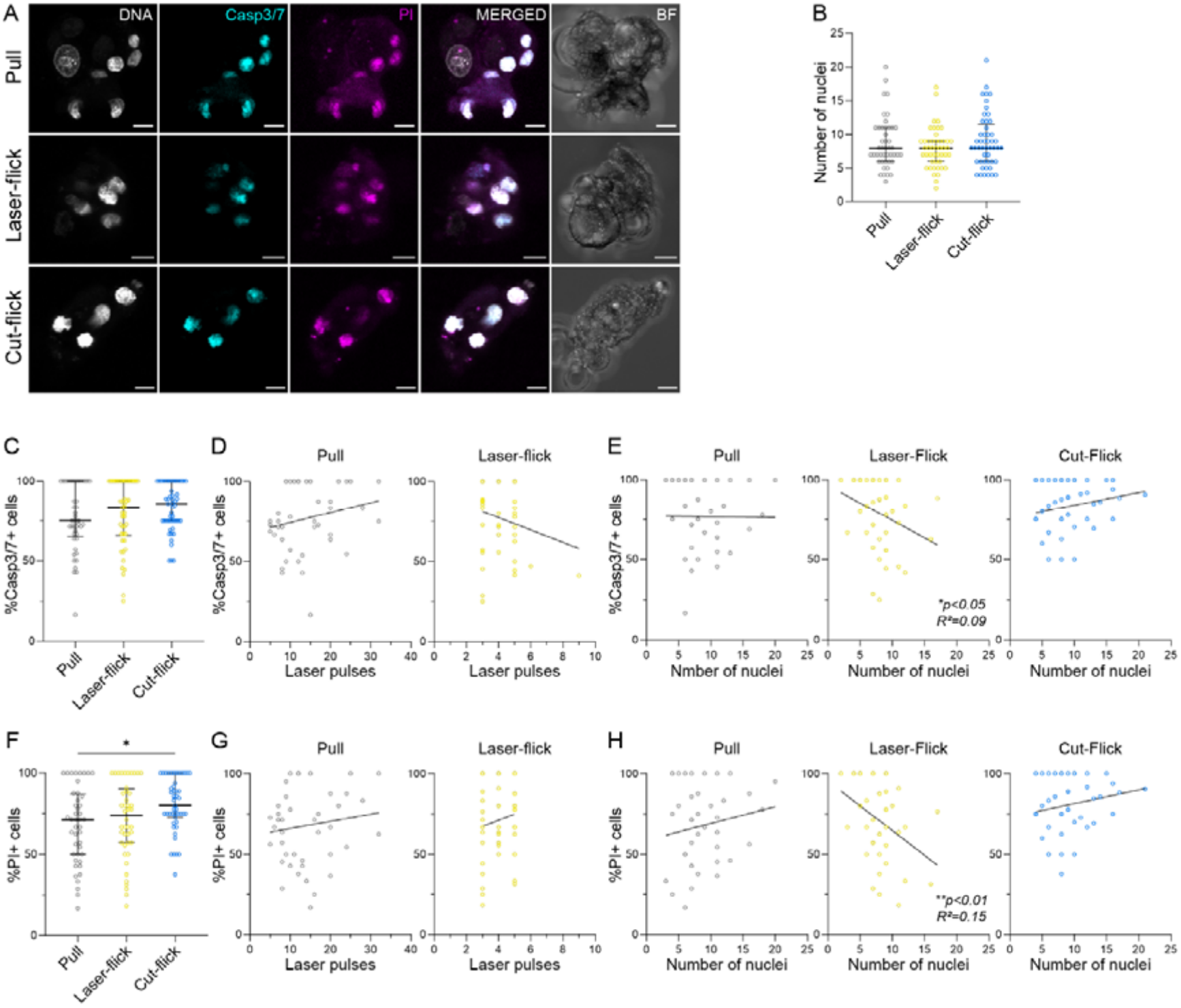
Live imaging of TE biopsies reveals exact cell numbers, percentage of early apoptosis and cell viability depending on the biopsy technique: In each graph, each dot represents a single TE biopsy. Three biopsy techniques: pull (grey), laser-flick (yellow) and cut-flick (blue). **(A)** Orthogonal projection after live-imaging of a TE biopsy sample obtained by pull, laser-flick or cut-flick technique. Biopsy samples were live-stained with Nucblue to visualise DNA (white), Casp3/7 for early apoptosis (cyan) and propidium iodide (PI) for cell viability (magenta). Scale bar=20 µm. **(B)** Graph shows live-imaging quantification of nuclei (defined as DNA+) per TE biopsy per technique: pull (grey, n= 45), laser-flick (yellow, n=46) and cut-flick (blue, n=49). Kruskal-Wallis with Dunn’s multiple comparison (p>0.05) was performed. Data is represented as median ± interquartile range. **(C)** Graph shows percentage of Casp3/7+ cells per TE biopsy per technique: pull (grey, n= 45), laser-flick (yellow, n=46) and cut-flick (blue, n=49). Kruskal-Wallis (p>0.05) was performed. Data is represented as median ± interquartile range. **(D)** Simple linear regression between percentage of Casp3/7+ cells and number of laser pulses, for both pull (n=45) and laser-flick (n=46) techniques. The solid line indicates the best-fit regression line (pull: R^2^ = 0.05; p=0.15, laser-flick: R^2^ = 0.04; p= 0.19) **(E)** Simple linear regression between the percentage of Casp3/7+ cells and biopsy sample size per technique: pull (grey, n= 45), laser-flick (yellow, n=46) and cut-flick (blue, n=49). The solid line indicates the best-fit regression line. Pull biopsy samples (R^2^ = 0.00008; p=0.90), laser-flick samples (R^2^ = 0.09; p=0.04) and cut-flick samples (R^2^ = 0.04; p=0.14) **(F)** Graph shows quantification of propidium iodide (PI) live imaging per biopsy technique: pull (grey, n= 44), laser-flick (yellow, n=44) and cut-flick (blue, n=47). Kruskal-Wallis followed by Dunn’s multiple comparison test (*Adjusted p =0.02) was performed. Data is represented as median ± interquartile range. **(G**) Simple linear regression between the percentage of PI+ cells and number of laser pulses, for both pull (n=44) and laser-flick (n=44) techniques. The solid line indicates the best-fit regression line (pull: R^2^ = 0.018; p=0.38, laser-flick: R^2^ = 0.004; p= 0.68) **(H)** Simple linear regression between percentage of PI+ cells and number of nuclei per TE biopsy, for all techniques. The solid line indicates the best-fit regression line. TE biopsies obtained by pull are shown in grey (n=44, R^2^ = 0.03 and p=0.2), by laser-flick in yellow (n=44, R^2^ = 0.15 and p= 0.0087) and by cut-flick in blue (n=47, R^2^ = 0.039 and p=0.18).

#### Early apoptosis

We next quantified the percentage of apoptotic cells as Casp3/7+ cells over the total number of DNA+ cells per biopsy sample. This showed that biopsy samples contained 75% [16.67-100.00%], 83.33% [25.00-100.00%] and 85.71% [50.00-100.00%] apoptotic cells after pull, laser-flick and cut-flick biopsy, respectively (p >0.05; Figure 2C). Interestingly, cut-flick always induced at least 50% apoptosis in the TE biopsies. Because both pull and laser-flick are laser-assisted methods, we also recorded the number of laser pulses required to perform the TE biopsy. The median number of laser pulses administered were 12.00 [5-32] for pull and 4.00 [3-5] for laser-flick biopsies (p<0.0001, Figure S1I). The number of laser pulses was plotted against the percentage of Casp3/7+ cells per TE biopsy and revealed no significant correlation for either technique (Figure 2D). Lastly, we investigated the correlation between the percentage of apoptotic cells and the number of nuclei per biopsy method and all methods combined (Figure 2E, S1E). TE biopsies obtained through laser-flick showed a negative correlation between the proportion of apoptotic cells and the number of nuclei in the biopsy (p =0.04, Figure 2E). A parallel comparison of all biopsy techniques showed no significant differences for laser pulses or number of cells with proportion of apoptotic cells (Figure S1E).

#### Cell viability

We excluded an additional five biopsy samples for cell viability analysis due to inadequate PI staining (Figure 1A). The percentage of non-viable cells, determined as PI+ cells over total DNA+ cells, was significantly higher in cut-flick biopsy samples (80.00% [37.50-100.00%]), when compared to pull biopsy samples (71.43% [16.67-100.00%]) (p =0.02) but not when compared to laser-flick biopsy samples (73.95% [18.18-100.00%], p<0.05) (Figure 2F). The number of laser pulses administered to obtain the biopsy sample was not significantly correlated with the proportion of non-viable PI+ cells (Figure 2G) for either of the laser-assisted biopsy methods. Some biopsy samples showed lower percentages of non-viable cells even after more than 20 laser pulses than biopsies generated with less than 10 laser pulses. We found a negative correlation between the proportion of non-viable cells and the number of nuclei in the TE biopsy, exclusively in TE biopsies obtained through laser-flick (Figure 2H, p=0.0087). When combining all biopsies (three techniques), we did not identify a correlation between biopsy size and PI positive cells (Figure S1H). Lastly, we compared the operator’s estimation of biopsied cells to the exact number of nuclei detected by staining. The red line indicates perfect agreement between the estimated number and counter number of cell for each biopsy sample. Although a correlation between estimated and counted cells was observed in two operators, the graphs clearly illustrate that accurate estimation of biopsied cell number remains challenging (Figure S1J).

### Different biopsy methods do not influence sequencing quality or diagnostic outcome for PGT-A

After live imaging, all TE biopsies were tubed, and the chromosomal content was analysed by low-coverage whole genome sequencing, further referred to as comprehensive chromosome analysis (CCA).

As mentioned, our dataset included two different sources of vitrified blastocysts donated for research: 89 post-PGT-M blastocysts (44 euploid, 1 mosaic and 44 aneuploid) and 63 unbiopsied blastocysts. The 44 aneuploid blastocysts contained at least one whole chromosomal aneuploidy in all cells analysed, and the mosaic blastocyst contained multiple mosaic aneuploidies. Of the biopsied blastocysts, 105 biopsy samples were included for CCA (Table 1 and Figure 1). From these, 3/105 samples failed amplification, resulting in a 97.14% amplification success rate. Nine out of 105 biopsies (8.6%) failed sequencing QC (i.e. QC-SD>0.125, see methods). Representative genome-wide CNV plots for euploid, mosaic and aneuploid TE biopsies are shown in Figure 3A.

**Table 1.**
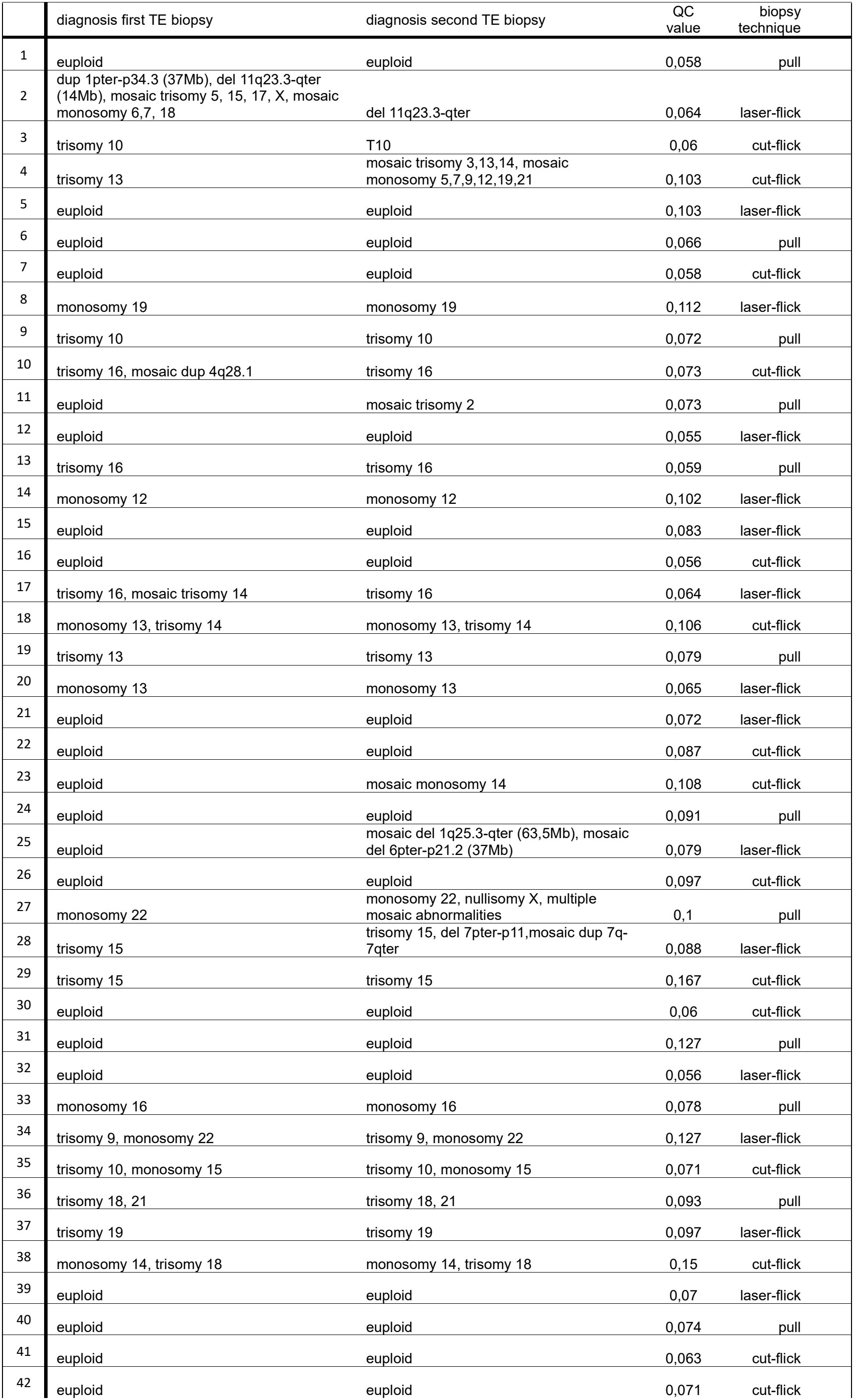
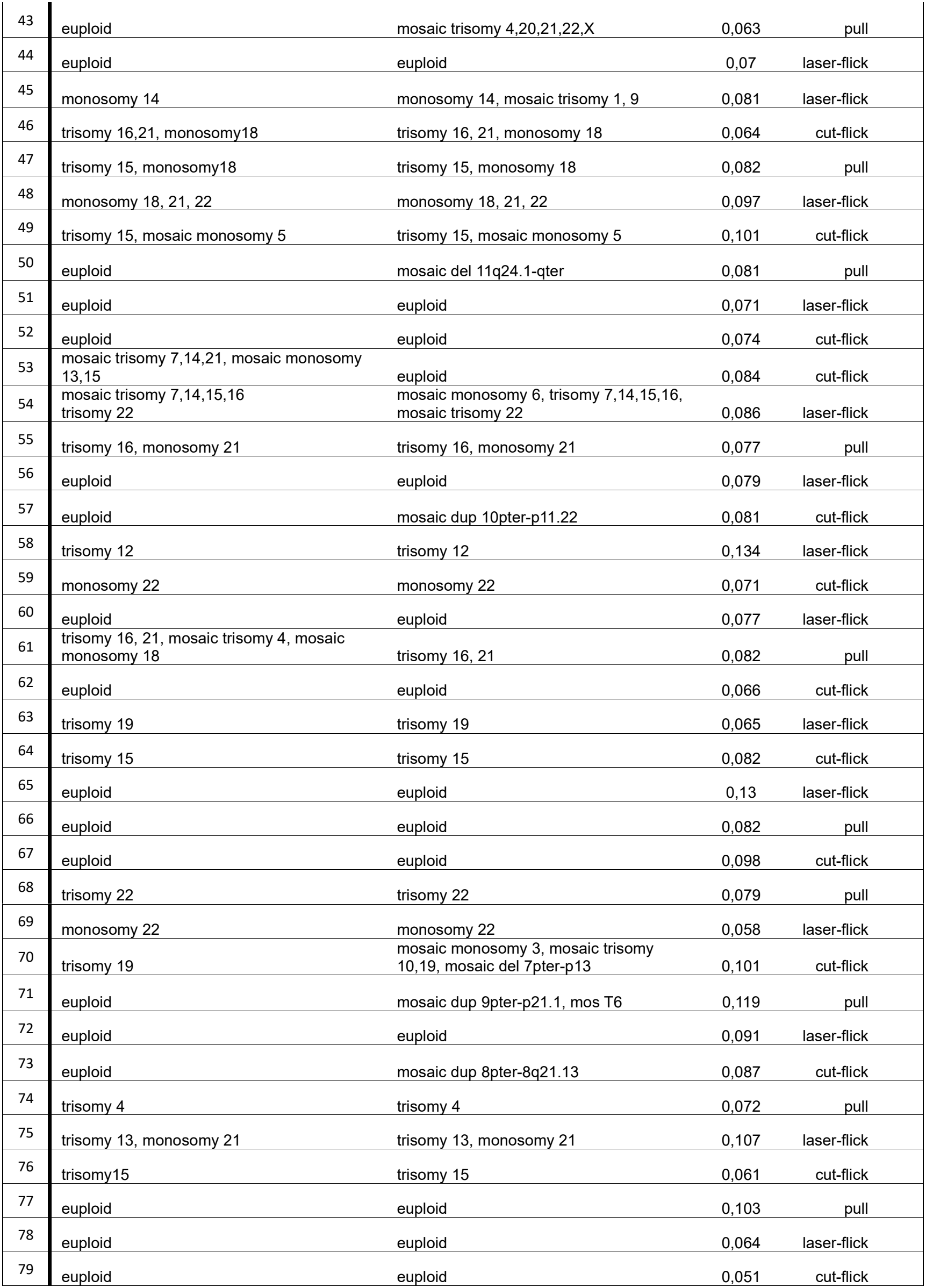
Concordance between first and second trophectoderm biopsy.

**Figure 3.**
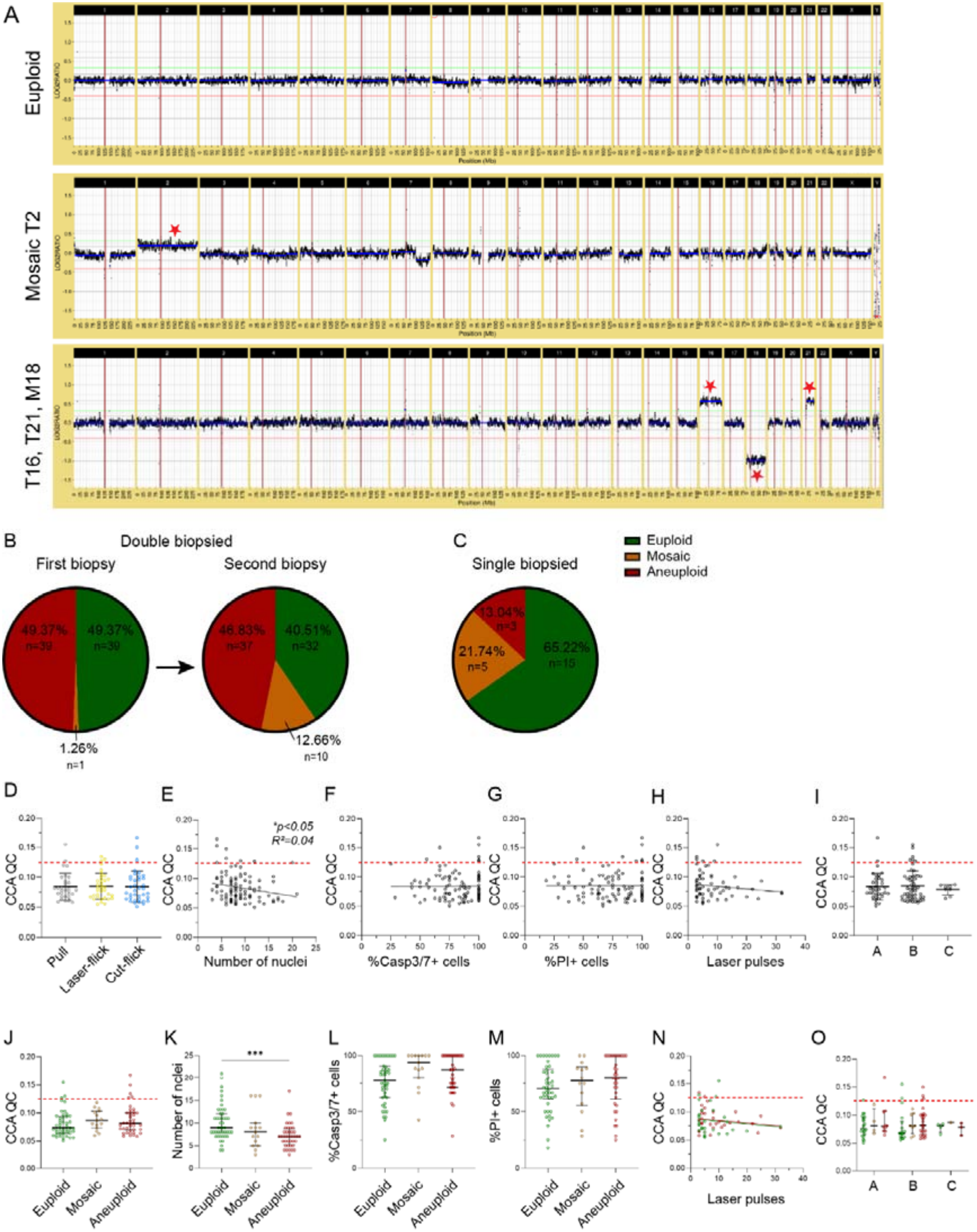
Effect of different biopsy techniques on biopsy quality, diagnostic outcome, and the effect of blastocyst ploidy on the biopsy sample: In each graph, the dots represent a single-biopsy sample and unless stated otherwise Kruskal-Wallis was performed followed by Dunn’s multiple comparison test as statistical test and data is shown as median with interquartile range. The interrupted red line indicates the threshold for poor quality biopsy sample (>0.125). Three biopsy techniques: pull (grey), laser-flick (yellow) and cut-flick (blue); euploid (green) and aneuploid (red). **(A)** Copy Number Variation plots from euploid, mosaic (Trisomy 2) and aneuploid (Trisomy 16, Monosomy 18 and Trisomy 21) blastocyst, after CCA following TE biopsy. Full and mosaic aneuploidies are indicated with red asterisk. **(B)** Pie chart indicating CCA diagnosis in double biopsied blastocysts (n=79). Diagnosis after a first biopsy: euploid (49.37%, n=39, green), mosaic (1.26%, n=1, orange), aneuploid (49.37%, n=39, red). Diagnosis after a second biopsy: euploid (40.51%, n=32, green), mosaic (12.66%, n=10, orange), aneuploid (46.83%, n=37, red). **(C)** Pie chart indicating CCA diagnosis in single biopsied blastocysts (n=23): euploid (65.22%, n=15, green), mosaic (21.74%, n=5, orange), aneuploid (13.04%, n=3, red) **(D)** Graph shows QC values per biopsy technique (p >0.05). Sample sizes are the following: pull (grey, n= 30), laser-flick (yellow, n= 35) and cut-flick (blue, n= 37). **(E)** Simple linear regression between QC values after CCA and number of nuclei, independent of the biopsy technique. The solid line indicates the best-fit regression line (n=102, R^2^ = 0.04 and *p=0.04). **(F)** Simple linear regression between QC values after CCA and % of Casp3/7+ cells, independent of the biopsy technique. The solid line indicates the best-fit regression line (n=102, R^2^ = 0.00003 and p=0.96). **(G)** Simple linear regression between QC values after CCA and percentage of PI+ cells, independent of the biopsy technique. The solid line indicates the best-fit regression line (n=98, R^2^ = 0.000003 and p=0.99). **(H)**. Simple linear regression between QC values after CCA and number of laser pulses administered, independent of the biopsy technique. The solid line indicates the best-fit regression line (n=65, R^2^=0.02 and p=0.28). **(I)** Graph shows QC values following CCA per Gardner score given before TE biopsy, ranking from top (A) to good (B) and poor (C) quality TE, independent of the implemented biopsy technique. Sample sizes are the following: score A (n= 36), B (n= 53) and C (n=8), Adj. p>0.05. **(J)** Graph shows QC values following CCA depending on the ploidy status of the blastocysts post-warming, independent of the implemented biopsy technique. Mann-Whitney was selected as statistical test, with following sample sizes: euploid (green, n=47), mosaic (brown, n=15) and aneuploid (red, n= 40), p>0.05. **(K)** Graph shows number of nuclei per TE biopsy depending on the ploidy status of the blastocysts post-warming, independent of the implemented biopsy technique. Mann-Whitney was selected as statistical test, with following sample sizes: euploid (green, n= 47), mosaic (brown, n=15) and aneuploid (red, n= 40), ***p =0.0003. (**L)** Graph shows percentage of Casp3/7+ cells per biopsy depending on the ploidy status of the blastocysts post-warming, independent of the implemented biopsy technique. Mann-Whitney was selected as statistical test, with following sample sizes: euploid (green, n=44), mosaic (brown, n=15) and aneuploid (red, n= 40), p>0.05. (**M**) Graph shows percentage of PI+ cells per biopsy sample depending on the ploidy status of the blastocysts post-warming, independent of the implemented biopsy techniques. Mann-Whitney was selected as statistical test, with following sample sizes: euploid (green, n= 46), mosaic (brown, n=14) and aneuploid (red, n= 38), p>0.05 (**N**) Simple linear regression between QC values after CCA and laser pulses, euploid vs aneuploid samples. The solid line indicates the best-fit regression line: euploid (green, n=31, R^2^ = 0.013 and p>0.05), mosaic (brown, n=7, R^2^= 0.15 and p>0.05) and aneuploid (red, n=26, R^2^ = 0.013 and p>0.05). (0) Graph shows QC values following CCA per Gardner score given before TE biopsy, ranking from top (A) to good (B) and poor quality TE (C), per ploidy status: score A (euploid: green, n=22; mosaic: brown, n= 4; aneuploid, red, n= 10), B (euploid: green, n=18; mosaic, brown, n=8; aneuploid: red, n= 27) and C (euploid: green, n=4; mosaic, brown, n= 1; aneuploid: red, n=3), Adj. p >0.05.

Out of 102 diagnosed samples (Figure 1A), 47 were classified as euploid, 15 as mosaic and 40 as aneuploid. Of these, 79 blastocysts had been previously biopsied. Individual aneuploidy outcomes of each re-biopsied blastocyst were compared with the initial TE biopsy outcome (1^st^ biopsy) to assess concordance (Table 1). Following the first TE biopsy, blastocysts were diagnosed as euploid (49.37%, n=39), mosaic (1.26%, n=1) or aneuploid (49.37, n=39) (Figure 3B). The percentage of blastocysts classified as euploid after a first biopsy decreased from 49.37% (n=39) to 40.51% (n=32). In parallel, the percentage of blastocysts classified as aneuploid decreased from 49.37% (n=39) to 46.83% (n=37). In contrast, more mosaicism was detected after a second biopsy (12.66%, n=10) (Figure 3B). Importantly, no euploid-aneuploid discordances were identified. We identified 19/79 biopsies as partly discordant due to mosaicism. In 3 out of 19 samples, a meiotic aneuploidy identified in the first biopsy was also detected in the second biopsy, however, the second biopsy revealed an additional meiotic abnormality as well as additional mosaic abnormalities. The remaining discordances were either aneuploid-mosaic (7/19) or euploid-mosaic discordant (8/19). Of the 23 single-biopsied blastocysts, 65.22% (n=15) were diagnosed as euploid, 21.74% (n=5) as mosaic and 13.04% (n=3) as aneuploid (Figure 3C).

**Table 1.**
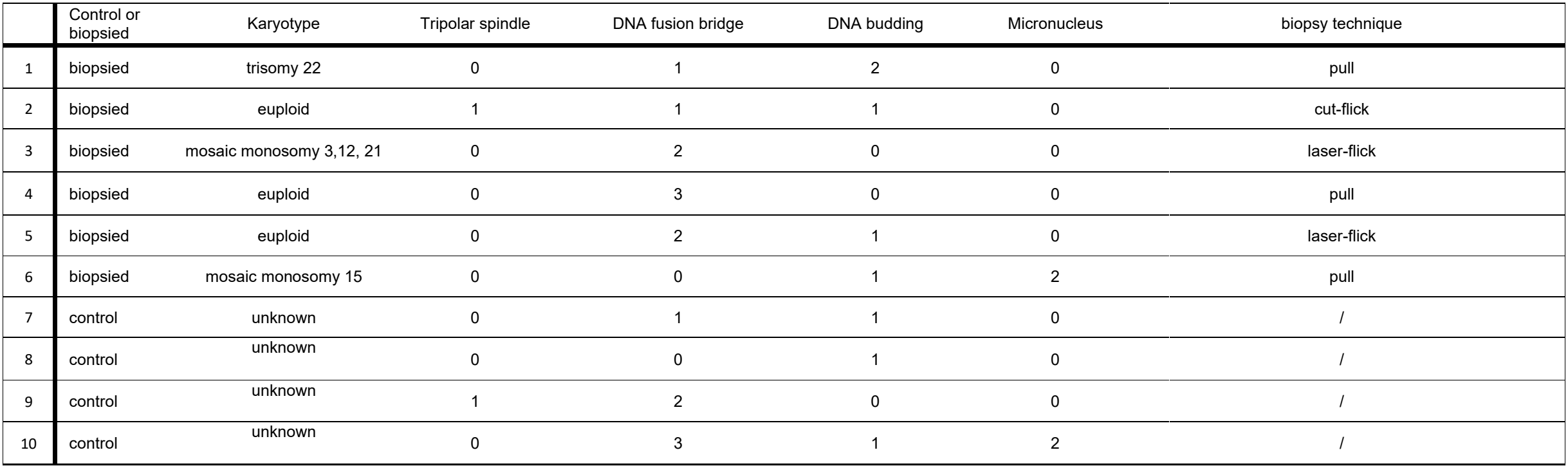
Details on mitotic error in live imaged blastocysts with karyotype and biopsy technique.

To exclude method bias on the QC values we compared our values to clinical samples that were not live-imaged (Figure S2A). We further checked if the sequencing QC was influenced by any of the following parameters: biopsy technique, number of cells in the biopsy, percentage of early apoptotic and non-viable cells, number of laser pulses, morphological quality of TE and genomic composition (Figure 3D-I). We found that the number of cells per biopsy was positively correlated with better QC (R^2^ = 0.04; p=0.04) (Figure 3E), although this correlation disappeared when QC values were stratified per biopsy technique (Figure S2B). Neither percentage of apoptotic cells nor number of laser pulses was correlated to QC. Similarly, no differences in median QC values were found between techniques (pull (0.079 [0.058-0.155]), laser-flick (0.081 [0.055-0.134]) and cut-flick (0.078 [0.051-0.167]) (Figure 3D); or between TE grade (top (score A) (0.0785 [0.051-0.167]), good (score B) (0.077 [0.056-0.155]) and poor (score C) quality TE (0.081 [0.064-0.087]), (Figure 3I). Following the same trend, similar QC values were observed for biopsies from euploid (0.074 [0.051-0.155]), mosaic (0.087[0.06-0.119]) and aneuploid blastocysts (0.082 [0.058-0.167]) (Figure 3J), also when stratified per technique (Figure S3A).

Furthermore, we compared biopsies of different chromosomal content (euploid, mosaic, aneuploid) in terms of number of nuclei, percentage of apoptotic cells, laser pulses and morphological TE quality. We found that the median number of nuclei in TE biopsies was significantly higher in euploid samples (9 [4-21]) compared to aneuploid samples (7 [3-17], p=0.003), but not when compared to mosaic samples (8 [3-16]) (Figure 3K). For pull biopsies we also identified significantly more nuclei in euploid (9 [4-20]) compared to aneuploid biopsy samples (11 [4-21) p=0.02), but not for biopsy samples obtained from laser-flick or cut-flick. (Figure S3C). The chromosomal status had no influence on the percentage of apoptotic cells in the biopsy samples (Figure 3L and S3E). Nevertheless, mosaic pull biopsies (50.00% [28.57-87.50%]) showed a decreased level of PI+ cells compared to mosaic cut-flick biopsies (88.89% [75-100%], p=0.02) (Figure 3M and S3G). More laser pulses were significantly correlated with better QC values only in euploid biopsy samples acquired through pull method (Figure S3B; R^2^ = 0.34; p=0.01). No other effect was identified between biopsy techniques and chromosomal content (Figure 3N, 3O, S3D, S3F and S3H).

### Trophectoderm biopsy can adversely impact proliferation potential in single-biopsied blastocysts

We also wanted to test whether TE biopsy in general, and different biopsy techniques in particular, affected blastocyst integrity. Therefore, we assessed apoptosis (Casp3/7) and proliferation (Ki67) in single-biopsied blastocysts from experiment 2 (see Methods) and investigated the relation with the number of DNA positive cells in the remaining blastocyst and the number of laser shots applied (Figure 4A).

**Figure 4.**
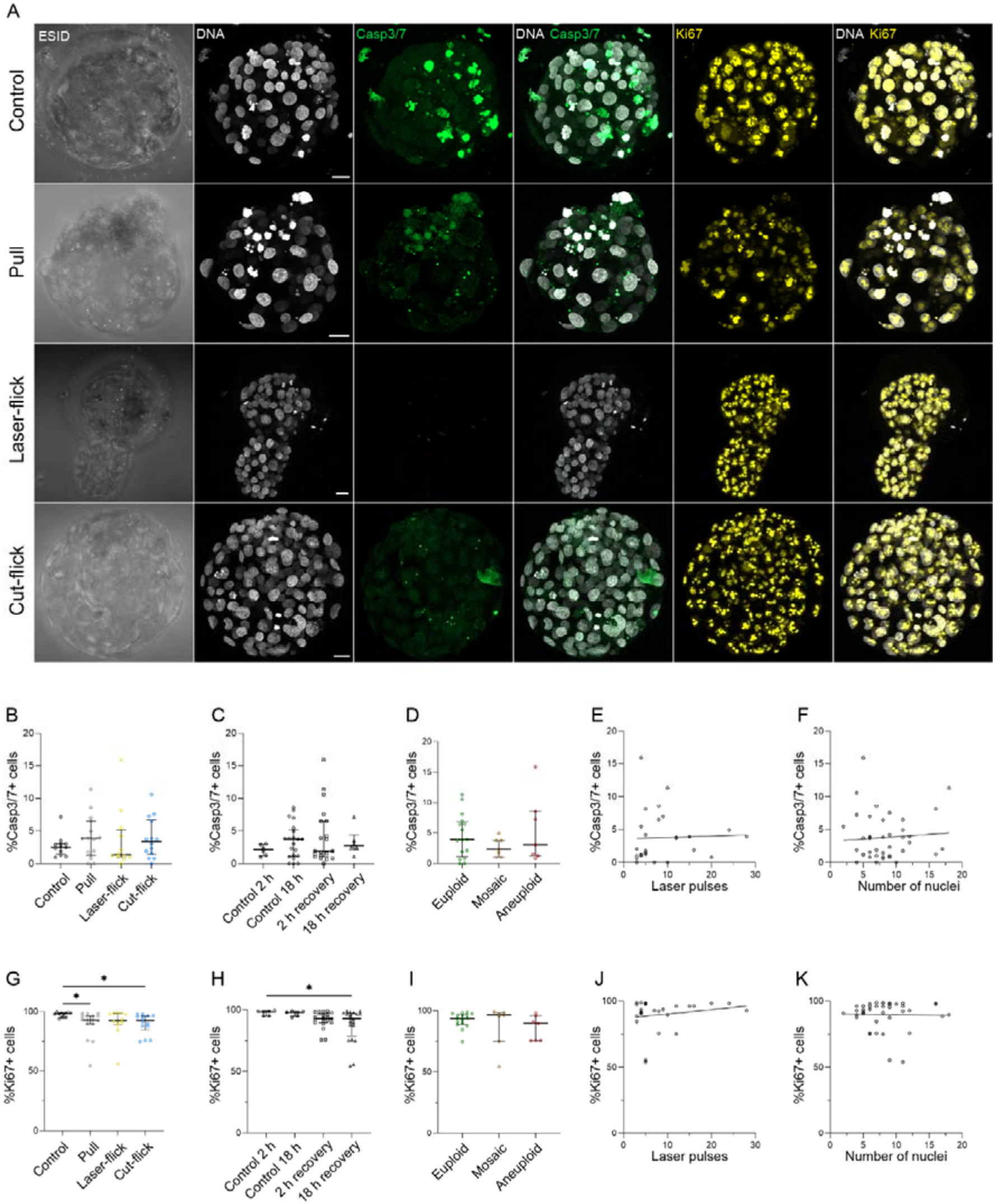
Analysis of proliferation and apoptosis in human blastocysts following trophectoderm biopsy: In each graph, the dots represent a single blastocyst and unless stated otherwise Kruskal-Wallis was performed followed by Dunn’s multiple comparison test as statistical test and data is shown as median with interquartile range. Three biopsy techniques: pull (grey), laser-flick (yellow) and cut-flick (blue) **(A)** Orthogonal projection of immunostaining results of control non-biopsied blastocysts and blastocysts following TE biopsy by pull, laser-flick or cut-flick. Blastocysts were stained with DNA (white), Casp3/7 (green) and Ki67 (yellow) Scale bar= 20µm **(B)** Percentage Casp3/7+ cells for control non-biopsied blastocysts (n=12) and per technique (pull n=15, laser-flick n=12 and cut-flick n=14), p>0.05 **(C)** Percentage Casp3/7+ cells for control non-biopsied blastocysts (control 2 h n= 6, control 18 h n=6), 2 h recovery blastocysts (n=21) and 18 h recovery blastocysts (n=20), p>0.05 **(D)** Percentage Casp3/7+ cells for euploid (green, n=16), mosaic (brown, n=7) and aneuploid blastocysts (red, n=7), p>0.05 **(E)** Simple linear regression between % of casp3/7+ cells and laser pulses, independent of the techniques. The solid line indicates the best-fit regression line (n=27, R^2^ = 0.0014 and p= 0.85) **(F)** Linear regression between percentage of Casp3/7+ cells and number of nuclei per biopsy sample, independent of the techniques. The solid line indicates the best-fit regression line (n=41, R^2^ = 0.006 and p= 0.63) **(G)** Percentage Ki67+ cells for control blastocysts (n=12) and per technique (pull n=15, laser-flick n=12 and cut-flick n=14), p=0.01 **(H)** Percentage Ki67+ cells for control blastocyst (2 h control, n=6; 18 h control, n=6), 2 h recovery blastocysts (n=21) and 18 h recovery blastocysts (n=20), p=0.048 **(I)** Percentage Ki67+ cells for euploid (green, n=16), mosaic (brown, n=7) and aneuploid blastocysts (red, n=7), p>0.05 **(J)** Simple linear regression between % of Ki67+ cells and laser pulses, independent of the biopsy techniques. The solid line indicates the best-fit regression line (n=27, R^2^ = 0.034 and p>0.05) **(K)** Linear regression between % of Ki67+ cells and number of nuclei per TE biopsy, independent of the techniques. The solid line indicates the best-fit regression line (n=41, R^2^=0.0006 and p>0.05).

#### Apoptosis

The proportion of Casp3/7+ cells in biopsied blastocysts was similar among techniques (pull: 3.82% [0.00-11.34%], laser-flick: 1.77% [0.00-15.89%], cut-flick: 3.70% [0.00-10.57%]) and comparable to the low levels observed in control blastocysts (2.67% [0.93-7.09%]) (Figure 4B). Additionally, neither the duration of recovery nor the chromosomal status of the blastocyst influenced Casp3/7 levels (Figure 4C,4D, S4A and S4B). Notably, the percentage of Casp3/7+ cells detected in the TE biopsies was not reflected in the level of apoptotic cells observed in the corresponding blastocysts (Figure S4E). Neither the number of laser pulses nor the number of cells in the TE biopsy, were correlated to the number of Casp3/7+ cells in the remaining blastocyst, also after stratification per technique (Figure 4E, 4F, S4C and S4D). For example, even after 28 laser pulses, the proportion of Casp3/7+ cells in the blastocyst remained at 4%.

#### Proliferation

In contrast to apoptosis, the proportion of proliferative cells (Ki67+) cells per blastocyst was significantly lower after pull (92.91% [54.12-98.41%], p=0.03) or cut-flick (92.59% [74.87-97.98%], p= 0.01) when compared to non-biopsied blastocysts (98,10% [93.70-99.53%]). The percentage of proliferating cells in laser-flick (92.57% [55.50-98.97]) blastocysts was not significantly decreased in relation to control blastocysts (Figure 4G). Even after 18 hours of recovery, biopsied blastocysts (92.97% [54.12-98.76]) were unable to reach the proliferation potential of control blastocysts (98.41% [94.93-99.13], p=0.04) (Figure 4H). Furthermore, neither chromosomal status nor recovery time per technique influenced the percentage of Ki67 positive cells (Figure 4I, S4F and S4G). Similarly, the number of laser pulses and the number of cells in the TE biopsy were not significantly correlated to the percentages of proliferating cells observed in the blastocysts post-biopsy (Figure 4J, 4K, S4H and S4I).

Our findings indicate that none of the applied TE biopsy techniques increased apoptosis but can negatively impact proliferation in single-biopsied blastocysts.

### Abnormal mitotic events are not induced by trophectoderm biopsy

Following 2 hours recovery after biopsy, blastocysts subjected to pull (n=4), laser-flick (n=3) and cut-flick (n=2) were stained with SPY555-DNA and monitored by overnight live imaging to assess cellular dynamics and (abnormal) mitotic events. As a control, vitrified non-biopsied blastocysts (n=4) were treated similarly (Figure 1B).

Normal mitotic cell divisions were observed in both non-biopsied control and biopsied blastocysts, demonstrating ongoing proliferation during live imaging (Figure 5A, Table 2). In addition, abnormal cell divisions were also visualized across both biopsied and control blastocysts. Notably, mitoses with a tripolar spindle, known to result in severe chromosome missegregations in the three daughter cells, were observed once in biopsied and non-biopsied blastocysts each (Figure 5B, Table 2).

**Figure 5.**
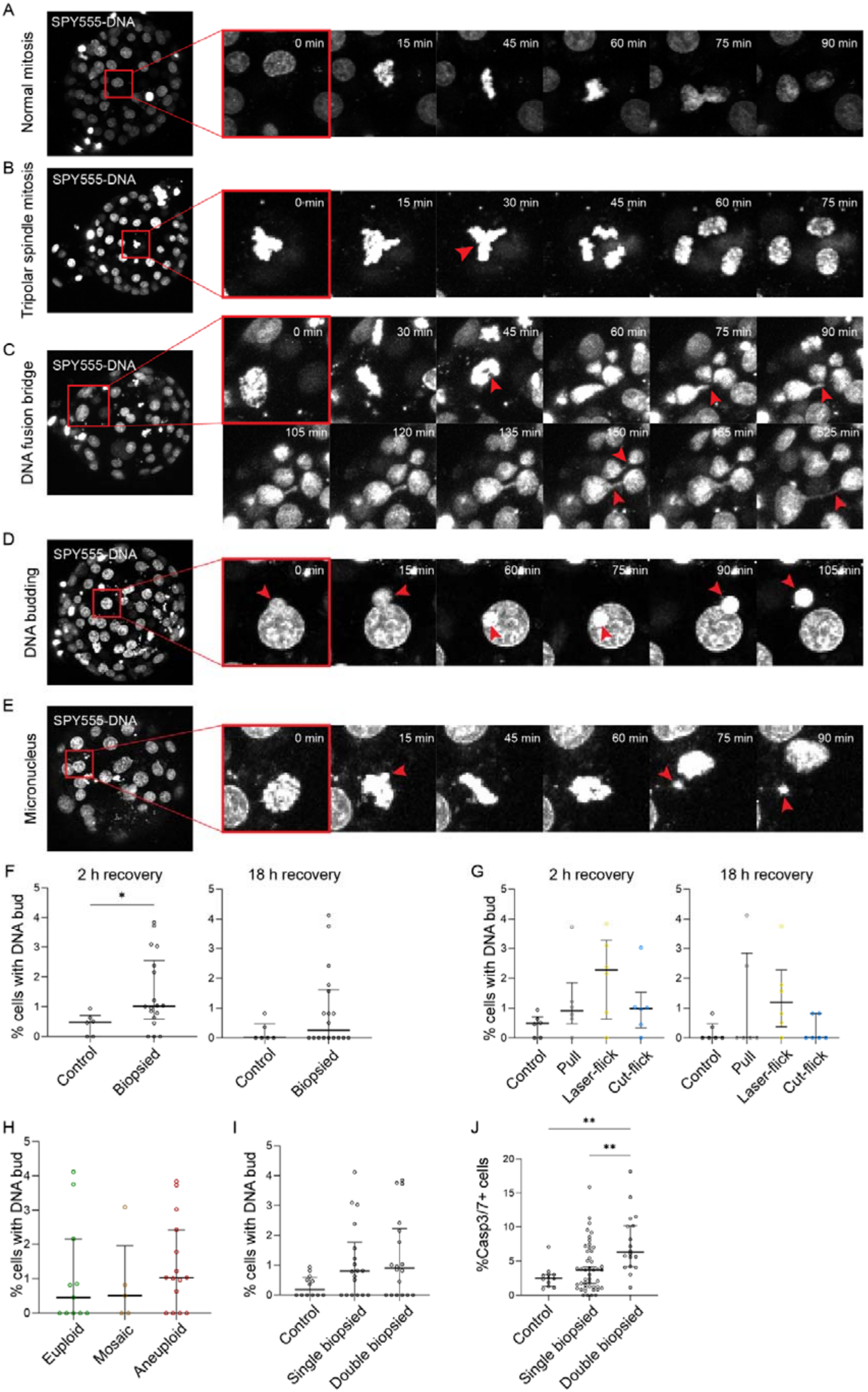
Abnormal mitotic events detected during live imaging in both control non-biopsied and biopsied blastocysts: All images are video stills of human blastocysts, both control vitrified non-biopsied (n=4) and vitrified biopsied blastocysts (n=9), live imaged with SPY555-DNA overnight **(A)** example of normal mitosis **(B)** formation of a tripolar spindle followed by division in three blastomeres **(C)** formation of two potential DNA fusion bridges near TE biopsy site **(D)** DNA budding followed by shedding of DNA into the cytoplasm **(E)** micronucleus formation resulting from missegregation **(F)** Percentage of nuclei with DNA buds, each dot represents one blastocyst. Analysis was performed on fixed blastocysts either 2 h post biopsy (Control (n= 6), biopsied blastocysts (n=18), Mann Whitney test, *p= 0.03) or 18 h post-biopsy (control blastocysts (n= 6), biopsied blastocysts (n= 18), Mann Whitney test, p>0.05). **(G)** Percentage of nuclei with DNA buds per technique, each dot represents one blastocyst. Analysis was performed on fixed blastocysts either 2 h (control (n= 6), biopsied blastocysts: pull(grey, n= 6), laser-flick (yellow, n=6) and cut-flick (blue, n=6), p>0.05) or 18 h post-biopsy (control blastocysts (n= 6), biopsied blastocysts: pull (grey, n= 6), laser-flick (yellow, n=6) and cut-flick (blue, n=6), Kruskal-Wallis followed by Dunn’s multiple comparison test, p>0.05) **(H)** Percentage of nuclei with DNA buds in euploid (green, n=11-, mosaic (brown, n=5) and aneuploid (red, n=15), each dot represents one blastocyst. Analysis was performed on fixed blastocysts. Kruskal-Wallis followed by Dunn’s multiple comparison test, p>0.05 **(I)** Percentage of nuclei with DNA buds in control, single-biopsied or double-biopsied blastocysts, each dot represents one blastocyst. Analysis was performed on fixed blastocysts: control (n= 12), single-biopsied blastocysts (n=18), double-biopsied blastocysts (n=18), Kruskal-Wallis followed by Dunn’s multiple comparison test, p>0.05 **(J)** Percentage of Casp3/7+ cells in control, single-biopsied or double-biopsied blastocysts, each dot represents one blastocyst. Analysis was performed on fixed blastocysts: control non-biopsied blastocysts (n= 12), single-biopsied blastocysts (n=47), double-biopsied blastocysts (n=18), Kruskal-Wallis followed by Dunn’s multiple comparison test, control vs. single biopsied blastocysts **p= 0.0026, single vs. double biopsied blastocysts **p=0.0017. Data is presented as median ± interquartile range.

Several mitotic events were characterized by the persistence of chromatin connections between daughter nuclei following anaphase (Figure 5C, Table 2). These so-called DNA-bridges persisted for several hours after cell division, although in some cases the DNA bridge was disrupted during the imaging period. Importantly, we identified DNA bridge formation in non-biopsied control blastocysts as well as in biopsied blastocysts, both near and distant from the biopsy site, regardless of the TE biopsy technique applied.

The formation of nuclear protrusions commonly referred to as DNA buds was observed in multiple cells across different biopsied and non-biopsied blastocysts. In multiple instances, these DNA buds detached from the nucleus, resulting in the extrusion and shedding of nuclear DNA (Figure 5D, Table 2).

Finally, our live imaging also revealed the formation of micronuclei, small extranuclear DNA fragments that arise as a result of a chromosome segregation error when this DNA is not reincorporated in the daughter nuclei (Figure 5E). The occurrence of micronuclei provides further evidence of ongoing genomic instability in the developing blastocyst.

All these mitotic errors confirm that a spectrum of mitotic abnormalities including tripolar cell division, DNA bridge formation, DNA budding and micronucleus formation can be detected in both biopsied and non-biopsied blastocysts and are not a consequence of any of the three applied TE biopsy techniques (pull, laser-flick of cut-flick). In the group of biopsied blastocysts, both euploid and aneuploid blastocysts showed mitotic errors (Table 2).

Next, we quantified the percentage of nuclei exhibiting a nuclear bud in blastocysts fixed after either a 2- or 18-hour recovery period post-biopsy performed by pull, laser-flick, cut-flick or post-warming for control blastocysts. The apoptotic cells detected did not overlay with the observed DNA buds. Significantly more cells with nuclear budding were observed 2 hours after TE biopsy (1.02% [0.00-3.85%]) compared to non-biopsied control blastocysts (0.49% [0.00-0.93%], p=.03) (Figure 5F). However, this increase was no longer evident after 18 hours of recovery (0.25% [0.00-4.12%]) as the percentage of nuclei with nuclear buds was similar to control blastocysts (0.00% [0.00-0.82%]), despite some outliers (Figure 5F). We further assessed whether these different levels of DNA budding could be attributed to a specific biopsy method. Although blastocysts biopsied by laser-flick showed the highest number of cells with nuclear buds, we did not observe a significant difference between pull, laser-flick or cut flick methods (Figure 5G). Also, the DNA budding was similar in euploid, mosaic and aneuploid biopsied blastocysts (Figure 5H).

As our dataset included both single-vitrified single-biopsied and single-vitrified double-biopsied blastocysts, we also evaluated the potential effect of single or double biopsy on nuclear budding. No differences were observed between these two groups (Figure 5I). In contrast, significantly more Casp3/7+ cells were present in double-biopsied, recovering blastocysts. Single-vitrified double-biopsied blastocysts had significantly more Casp3/7+ cells (6.28% [1.12-18.18%]) than both vitrified, non-biopsied control blastocysts (2.50% [0.93-7.09%], p=0.003) and single-vitrified single-biopsied blastocysts (3.70% [0.00-15.89%], p= 0.002) (Figure 5J).

Overall, TE biopsy was associated with a transient increase in blastocyst nuclear budding that resolved during blastocyst culture (18 hours). Double biopsy did not affect nuclear budding but was associated with increased apoptosis in the recovering blastocysts.

## Discussion

In this study, we analysed the potential effect of different TE biopsy techniques (pull, laser-flick and cut-flick) on biopsy samples, PGT-A outcomes and blastocyst cellular integrity. As a read-out, we investigated cell numbers per biopsy, the impact of the number of laser pulses, early apoptosis, cell viability, proliferation and the presence of aberrant mitotic errors.

We were able to determine the exact number of cells per biopsy using DNA live imaging rather than inferring the number of cells by comparison to a standard curve single-cell quantification using human fibroblasts, as was done previously (Neal et al., 2017). Overall, no significant differences were observed among techniques, and the median number of cells obtained for all methods fell within the recommended range of 5-10 cells per biopsy sample. Performing an accurate estimation on the number of cells per biopsy was proven quite challenging, as exemplified by all three operators. Often, the number of biopsied cells as established experimentally was underestimated by the operators. Although previous studies have reported a negative association between biopsy size and pregnancy outcome, the cell numbers were either estimated by the operator or indirectly measured through standard curve single cell quantification (Guzman et al., 2019; Neal et al., 2017; Zhang et al., 2016). Our findings highlight the difficulty for operators to accurately determine biopsy size and may provide additional context for interpreting these reported associations.

The newly tested biopsy pipette employed for cut-flicking features a narrow midsection designed to facilitate the collection of more uniform biopsy sizes (Xue et al., 2023). However, our data does not support this assumption, despite blastocysts of similar quality being selected for this study. Although no significant differences in biopsy size were observed between the three techniques, the laser-flick group yielded the lowest number of biopsies with more than 10 nuclei.

Next, we compared the level of early apoptosis (Casp3/7) and cell viability (PI) in samples obtained by pull, laser-flick and cut-flick. We also assessed the effect of the number of laser pulses administered and of the biopsy size on the presence of apoptosis and cell viability. Interestingly, although cut-flicking is a laser-free biopsy method, it induced at least 50% apoptosis in each TE biopsy and showed significantly more non-viable cells when compared to pull biopsies. Together with our findings that laser pulses did not affect apoptosis, we can conclude that apoptotic damage to the biopsy samples is not heat-induced, which is in line with other findings (Taylor et al., 2010; A. Victor et al., 2018).

In biopsy samples obtained through the laser-flick method, a significant correlation between a smaller biopsy size and higher percentages of apoptotic cells was observed. However, the level of apoptosis did not affect biopsy sample quality or diagnostic outcome for CCA and is therefore no issue. It has been reported previously that on average, 3.24 pulses are required to obtain a TE biopsy in fresh blastocysts (Coll et al., 2022), which is below the 13.8 and 4.0 laser pulses required for pull and laser-flick, respectively, in this study. The higher number of laser pulses required for pull biopsies in our experiments suggests that vitrified blastocysts may have a more rigid consistency compared to fresh blastocysts.

Chromosomal analysis was performed as routinely done in our PGT centre to provide information on whether the different biopsy procedures induce aneuploidies. In this study, we used single-vitrified double-biopsied and single-vitrified single-biopsied blastocysts. Since we live stained and imaged the TE biopsies prior to tubing, our experimental set-up is different to the clinical setting where biopsies are tubed immediately after TE biopsy on fresh blastocysts without staining. Nevertheless, we did not observe a significant difference between the sequencing QC values from our experiments and clinical samples, indicating that this experimental set-up on vitrified blastocysts is not a confounding factor. Overall, the QC values were not affected by biopsy method or percentage of apoptotic cells, and they improved with the number of nuclei as more DNA is available for chromosomal analysis. Others reported that 7-8 cells are required to obtain good molecular analysis (Capalbo et al., 2016; De Vos & De Munck, 2025; Zhang et al., 2016), and even though we have obtained good quality with small biopsies of merely two cells, aiming for 5-10 cells has provided the best quality following CCA. Another factor previously linked to biopsy CCA quality independently of biopsy technique is poor TE quality, either classified as morphological Gardner score C or a comparable in-house scoring system (Kuo et al., 2023; Zhang et al., 2016). This link was not supported by our data, however, our study included a lower number of poor-quality TE samples (C grade) than the aforementioned studies. In a study in which multiple biopsies of 32 blastocysts were analysed, resulting in 129 biopsy samples, samples from 16 blastocysts could not be interpreted due to high noise. Notably, all 16 blastocysts had previously been classified as aneuploid or aneuploid-mosaic (Sachdev et al., 2020). In contrast, our data did not show any significant differences in CCA QC according to euploid, mosaic or aneuploid status either when the techniques were analysed together or separately.

In contrast to our previous study, in which increased apoptosis was reported in complex aneuploid human blastocysts (Regin et al., 2024), we did not identify a higher percentage of early apoptotic cells in aneuploid biopsy samples or in the remaining blastocyst post-biopsy. Several differences between the studies may explain this discrepancy. First, our previous study included only complex aneuploid blastocysts, defined as carrying two or more meiotic aneuploidies, in which the effect on apoptosis is likely to be most pronounced. Indeed, activation of the p53 pathway and apoptosis was proportionate to the level of chromosomal imbalance, pointing towards a gene dosage effect (Regin et al., 2024). The current dataset, by contrast, also includes blastocysts with a single meiotic aneuploidy, with or without additional mitotic aneuploidies, which may result in a milder phenotype. Other studies have also reported stage- and lineage-specific differences. Martin et al. observed a higher proportion of apoptotic cells in the TE of mosaic and aneuploid blastocysts at 5 dpi, but not at 6 dpi, and no difference in the ICM (Martín et al., 2024). Victor et al. reported increased apoptosis in both the ICM and TE of mosaic and aneuploid blastocysts (A. R. Victor, Tyndall, et al., 2019). Taken together, these findings suggest that the extent of apoptosis in chromosomally abnormal embryos depends on the number and type of aneuploidies, the developmental stage and the cell lineage analysed. This may explain why no difference was detected in our dataset.

Our current analysis showed a lower cell number in aneuploid biopsy samples compared with euploid biopsy samples, which is consistent with previous findings demonstrating that aneuploid blastocysts contain fewer cells than euploid blastocysts (Regin et al., 2024; Shan et al., 2024; Wang et al., 2024). Overall, the euploid, mosaic or aneuploid status did not affect QC values, cell viability or the correlation between biopsy sample quality and number of laser pulses or TE quality.

We also evaluated the concordance between the CCA outcome of the first and second biopsy in 79 blastocysts and found no euploid-aneuploid discordances. When assessing uniform chromosomal concordance and including mosaic discordances, we found a 75.9% concordance rate between first and second biopsy which is higher than the 59.5% reported by Lawrenz and colleagues and similar to data shown by Popovic and colleagues (Lawrenz et al., 2019; Popovic et al., 2018). Mosaic discordances accounted for 20.2% of the results. Mosaic PGT-A findings are reported to show low concordances of 15-35% across multiple TE biopsies (Kim et al., 2022; Popovic et al., 2018; Sachdev et al., 2020; A. R. Victor, Griffin, et al., 2019). This low concordance is expected as mosaicism typically arises from post-zygotic mitotic errors and may therefore be spatially restricted within the blastocyst (Currie et al., 2022; Vázquez-Diez & Fitzharris, 2018). We classified 15.7% of our blastocysts as mosaic, which is substantially lower than the 58% reported in a recent study implementing single cell Karyosequencing that concluded chromosomal mosaicism to remain largely undetected with current PGT-A approaches (Chavli et al., 2026).

In the IVF lab, we routinely perform the ZP opening at 4 dpi, when most embryos reach compaction or early blastocyst stage. For early blastocysts it is sometimes possible to create the opening opposite to the forming ICM thereby reducing the risk of ICM damage on the day of biopsy. The evidence of ZP opening on 3 dpi causing mosaicism is contradicting, as some studies report no detectable effect (Zhao et al., 2019), an increase (Xiong et al., 2021) or a decrease (Yang et al., 2022) in mosaicism rates. However, our current experimental set-up does not allow to determine whether ZP opening on 4dpi followed by TE biopsy on 5 dpi affects the mosaicism rate.

In general, TE biopsy did not increase apoptosis in blastocysts irrespective of the biopsy method applied. Furthermore, chromosomal status, number of laser pulses administered to obtain the biopsy sample, or the biopsy size were not correlated to apoptosis in the recovering blastocyst. Others also showed that laser pulse length does not affect embryo development (Taylor et al., 2010). However, both laser-pull and pull-flick biopsy methods negatively impacted the blastocysts as these techniques resulted in a significantly decreased proliferation rate compared to non-biopsied blastocysts, independent of recovery time post-biopsy. In a retrospective analysis, pregnancies following frozen-thawed embryo transfer after PGT were associated with a higher relative risk of intra uterine growth restriction (IUGR) compared to pregnancies following conventional IVF (Hou et al., 2021). However, the authors noted that both blastomere and blastocyst biopsy were included in the analysis, and further investigation was needed. The reduced proliferation potential observed in our experiments may provide a potential mechanistic explanation for this increased risk of IUGR. While none of the other parameters investigated showed a direct negative impact, these findings stress that TE biopsy is not entirely innocuous and its use should be carefully balanced against the benefits of the PGT.

TE biopsy has been hypothesized to mechanistically induce cell cleavage abnormalities which can potentially cause mitotic errors in the cells (Domingo-Muelas et al., 2023). To test this, we observed biopsied and non-biopsied blastocysts overnight through live imaging combined with DNA staining. We observed that errors such as tripolar cell divisions, micronucleus formation, DNA budding with shedding into the cytoplasm and potential DNA fusion bridges are sporadically and naturally occurring in the developing blastocyst irrespective of the biopsy and genomic content. Nevertheless, TE biopsy did result in transient increased DNA budding 2 hours post-biopsy and fell back to background levels 18 hours post TE biopsy, irrespective of the biopsy method. The low percentages (<5%) of DNA budding reported here are in line with previously reported DNA budding in human blastocysts, although those blastocysts were fixed 30 minutes following biopsy in contrast to the 2-hour recovery time in our experiment (Domingo-Muelas et al., 2023). It is important to note that the budding quantification, for both our and other published data, was performed in fixed blastocysts meaning the findings reflect a single time point during development. Notably, budding events were less frequently observed during live imaging with only 8 events across 10 blastocysts live imaged for 18 hours compared with 57 events across 48 fixed blastocysts counted at 1 time point. This discrepancy raises the question if this could be linked to the fixation process. Moreover, vitrified embryos were reported to show a higher incidence of abnormal spindles as well as chromosome bridging compared to fresh blastocysts (Chatzimeletiou et al., 2012).

As PGT outcomes are not always conclusive, a second biopsy is sometimes required followed by re-vitrification of blastocysts (Guarneri et al., 2024; Navratil et al., 2020). Our data show that a second biopsy results in elevated apoptosis compared to non-biopsied and single-biopsied blastocysts. The increased apoptosis in re-biopsied blastocysts reported here may be one of the mechanisms behind the reduced live birth rates and increased miscarriage rates reported after re-biopsy and re-vitrification (Guarneri et al., 2024; Li Piani et al., 2025; Navratil et al., 2020; Theodorou et al., 2024). Despite these potential disadvantages of double biopsy and double vitrification, these blastocysts still show acceptable clinical outcomes (Li Piani et al., 2025).

Our findings should be interpreted in light of certain limitations including the fact that this was a single-centre study. Validation of our findings by others would therefore be valuable. This limitation was mitigated by the fact that the biopsies were performed by three independent operators. The blastocysts used in this study were donated for research and had therefore been vitrified, which could have influenced our findings since vitrification can also affect clinical outcomes (Bickendorf et al., 2024). The potential effect of vitrification on DNA budding should also be taken into consideration. Furthermore, since the blastocysts were fixed, their implantation potential could not be tested, nor could we report on any obstetric or neonatal outcomes.

Trophectoderm biopsy is the most popular biopsy method at present for PGT. However, comprehensive studies investigating the safety of TE biopsy and its potential effects on blastocyst development as well as obstetric and neonatal outcomes remain limited. This is particularly relevant given the ongoing debate on the clinical utility of PGT-A. The few studies evaluating clinical outcomes such as ongoing pregnancy rate, clinical pregnancy loss, live birth rate or reduced time to pregnancy have not demonstrated an overall cumulative benefit of PGT-A following TE biopsy compared to conventional IVF (Lensen et al., 2025; Munné et al., 2019; Rubio et al., 2017; Verpoest et al., 2018; Wilkinson et al., 2025; Yan et al., 2021). In the retrospective analysis by Hou and colleagues, pregnancies resulting from frozen embryo transfer following TE biopsy were associated with a higher incidence of gestational hypertension (Hou et al., 2021). Our finding of reduced proliferation potential in blastocysts following TE biopsy further supports the need for more research on the safety of TE biopsy. This is in line with the ESHRE guidelines on add-ons in reproductive medicine which currently do not recommend PGT-A (Lundin et al., 2023). Our findings also raise ethical questions regarding the routine use of PGT-A following TE biopsy as previously discussed by Mastenbroeck et al. (Mastenbroek et al., 2021). Non-invasive PGT (niPGT), in which spent culture medium is analysed to assess the chromosomal content of the blastocyst, is currently being explored as a safer alternative to blastocyst biopsy. With a concordance of 78% reported in recent studies between ICM and spent culture media, niPGT remains at the research stage and requires further validation prior to clinical application (Chen et al., 2021; Rubio et al., 2019). Building on promising results, niPGT may increase current clinical outcomes given that no damage is caused to the blastocyst.

In conclusion, our study demonstrates that different TE biopsy methods, including pull, laser-flick and cut-flick, do not influence sample quality or diagnostic outcomes for PGT. However, for the first time, we show that TE biopsy, in particular pull and cut-flick, reduced the blastocysts’ proliferation rates and may therefore adversely impact human blastocyst development and implantation. We also infer that abnormal mitotic events are not attributed to TE biopsy, as they are not increased in biopsied blastocysts. Furthermore, the need for a second biopsy should be carefully considered as re-biopsied blastocysts exhibited increased apoptosis. We would therefore recommend that the use of TE biopsy is carefully considered balancing its potential (adverse) effects against clinical benefits.

## Author’s role

C.J. designed the study, performed experiments, analysed the data and drafted the manuscript. E.F. performed CCA and revised the manuscript. M.T. and M.R. helped design the study and revised the manuscript. C.M.D. and A.H. assisted with analysis and revised the manuscript. W.B., P.V., A.V. performed TE biopsies, H.V.d.V., K.S. and N.D.M. designed the study and revised the manuscript.

## Acknowledgements

Biopsy and holding pipettes for the cut-flick technique were kindly provided by DonneVie Medical Technology (Shanghai) Co., Ltd.

## Figures

**Supplementary Figure S1.**
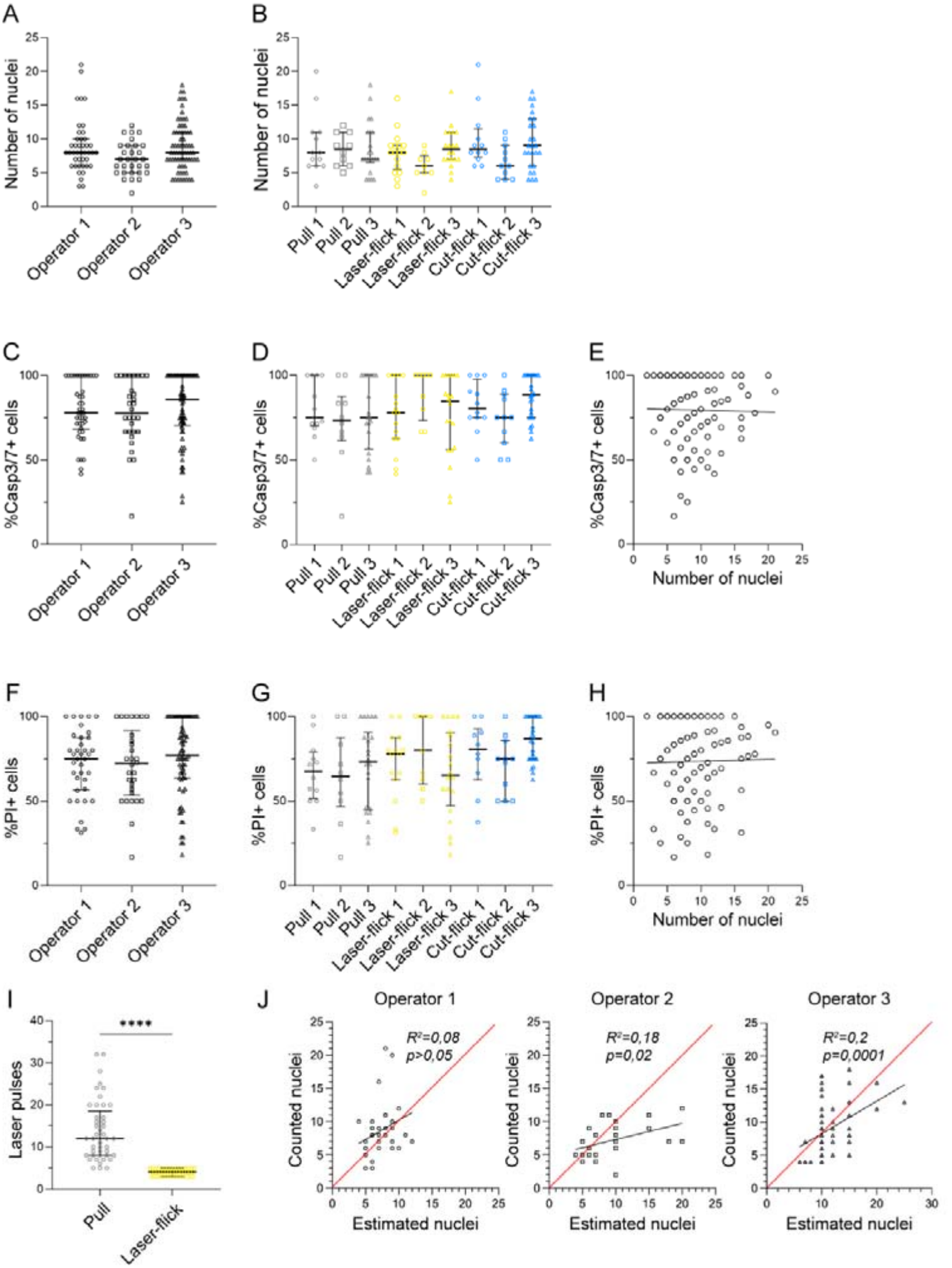
Inter-operator variability and detailed graphs on cell number, early apoptosis (Casp3/7) and cell viability (PI) per technique: In each graph, each dot represents a single-biopsy sample. Unless specified otherwise, Kruskal-Wallis followed by Dunn’s multiple comparison test was selected for statistical testing. Data is shown as median with interquartile range. Three biopsy techniques: pull (grey), laser-flick (yellow) and cut-flick (blue). **(*A*)** Graph shows live-imaging quantification of nuclei (defined as DNA+) per biopsy sample per operator (adj. p>0.05). **(B)** Graph shows live-imaging quantification of DNA+ cells per biopsy sample per operator per technique (adj. p>0.05) **(*C*)** Graph shows live-imaging quantification of % of Casp3/7+ cells per biopsy sample per operator (adj. p>0.05) **(D)** Graph shows live-imaging quantification of % of Casp 3/7+ cells per biopsy sample per operator per technique (adj. p>0.05) **(E)** Linear regression between % of Casp3/7+ cells and number of nuclei per TE biopsy, independent of the techniques. The solid line indicates the best-fit regression line (n=140, R^2^ = 0.0004 and p= 0.80) **(F)** Graph shows % of PI+ cells per biopsy sample per operator (adj. p>0.05). **(G)** Graph shows % of PI+ cells per biopsy sample per operator per technique (adj. p>0.05) **(H)** Simple linear regression between the % of PI+ cells and biopsy samples, independent of the technique. The solid line indicates the best-fit regression line (n=135, R2 = 0.00039 and p=0.82). **(I)** Graph shows quantification of the number of laser-pulses administered per technique requiring laser pulses: pull (grey, n= 45) and laser-flick (yellow, n=46). Mann-Whitney was performed (p<0.0001). **(J)** This graph shows the predicted number of nuclei by the different operators in relation to the counted number of nuclei (DNA+). The red line indicates where each biopsy sample should be located if the operators estimated correctly. Sample sizes are the following: operator 1 (n=37), operator 2 (n=28) and operator 3 (n=68).

**Supplementary Figure S2.**
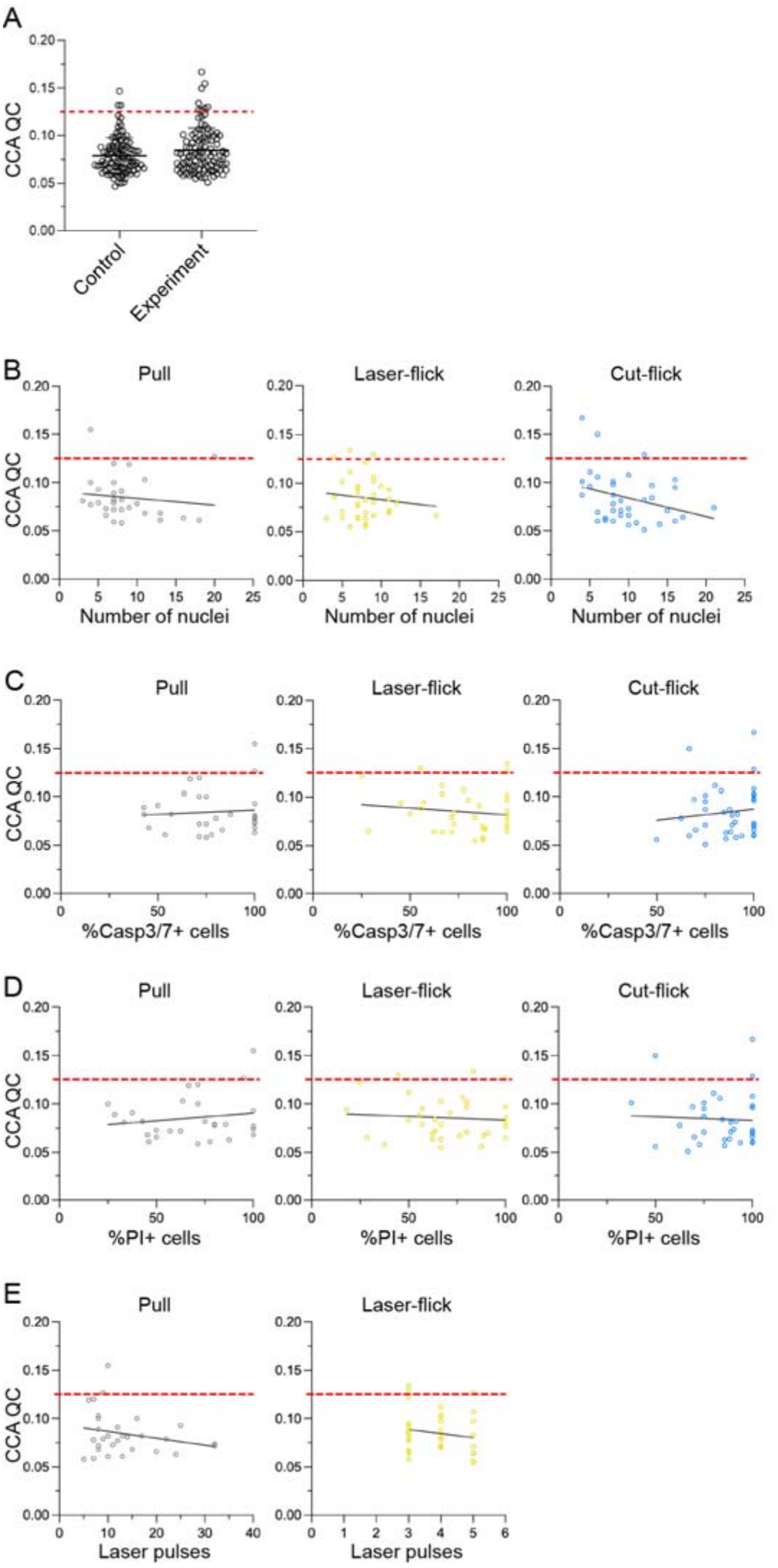
Analysis of biopsy quality per biopsy technique: In each graph, each dot represents a single TE biopsy. Three biopsy techniques: pull (grey), laser-flick (yellow) and cut-flick (blue). **(A)** Comparison of QC values after CCA between clinical cases/control samples (n=101) and experimental samples (n=102), p>0.05 **(B)** Simple linear regression between QC values and number of nuclei per TE biopsy, stratified per technique. The solid line indicates the best-fit regression line. Biopsy samples obtained by pull (n=30, R^2^ = 0.015 and p=0.51), laser-flick (n=35, R^2^ = 0.14 and p= 0.5) and cut-flick (n=37, R^2^ = 0.09 and p=0.07). **(C)** Simple linear regression between QC values and percentage of casp3/7+ cells, for all techniques. The solid line indicates the best-fit regression line. Biopsies obtained by pull (n=30, R^2^ = 0.006 and p=0.69), laser-flick (n=35, R^2^ = 0.18 and p= 0.47) and cut-flick (n=37, R^2^ = 0.013 and p=0.50). **(D)** Simple linear regression between QC values and percentage of PI+ cells, for all techniques. The solid line indicates the best-fit regression line. Biopsies obtained by pull (n=29, R^2^ = 0.03 and p=0.38), laser-flick (n=34, R^2^ = 0.006 and p= 0.66) and cut-flick (n=35, R^2^ = 0.002 and p=0.79). **(E)** Simple linear regression between QC values and laser pulses. The solid line indicates the best-fit regression line. Biopsies obtained by pull (n=30, R^2^ = 0.053 and p=0.22), laser-flick (n=35, R^2^ = 0.026 and p= 0.35).

**Supplementary Figure S3.**
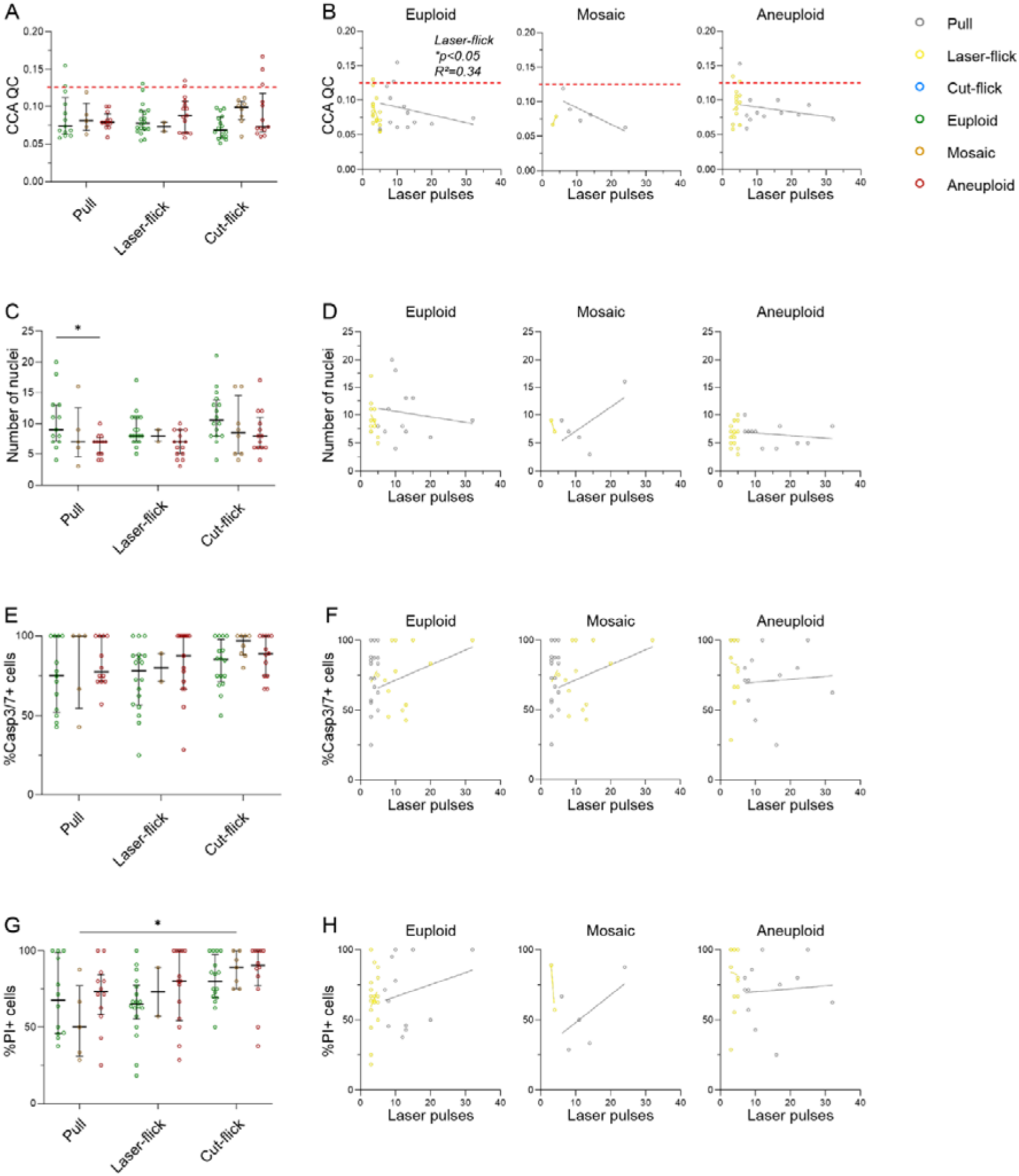
Detailed analysis of biopsy samples considering their ploidy status per technique: In each graph, each dot represents a single-biopsy sample. Unless stated otherwise the statistical test used was Kruskal-Wallis followed by Dunn’s multiple comparisons test. Data is shown as median with interquartile range. **(A)** Graph shows QC values for pull: euploid (green, n= 13), mosaic (brown, n=5) and aneuploid (red, n= 12); laser-flick: euploid (green, n= 18), mosaic (brown, n=2) and aneuploid (red, n=15); cut-flick euploid (green, n= 16), mosaic (brown, n=8) and aneuploid (red, n= 13), p>0.05 **(B)** Simple linear regression between QC value per biopsy sample and number of laser pulses per technique and ploidy. The solid line indicates the best-fit regression line. Euploid biopsy samples obtained by pull (n=13, R^2^ = 0.06 and p>0.05) and by laser-flick (n=18, R^2^ = 0.34 and *p= 0.01), mosaic biopsy samples obtained by pull (n=5, R^2^ = 0.64 and p>0.05) and laser-flick (n=2, R^2^ = 1, too small sample size), aneuploid biopsy samples obtained by pull (n=12, R^2^ = 0.14 and p>0.05) and by laser-flick (n=15, R^2^ = 0.10 and p>0.05) **(C)** Graph shows number of nuclei for pull: euploid (green, n= 13), mosaic (brown, n=5) aneuploid (red, n= 12); laser-flick: euploid (n= 18), mosaic (brown, n=2)) and aneuploid (red, n=15); cut-flick: euploid (green, n= 16), mosaic (brown, n=8) and cut-flick aneuploid (red, n= 13), p>0.05. **(D)** Simple linear regression between number of nuclei per biopsy sample and number of laser pulses per technique and ploidy. The solid line indicates the best-fit regression line. Euploid biopsy samples obtained by pull (n=13, R^2^ = 0.02 and p>0.05) and by laser-flick (n=18, R^2^ = 0.18 and p>0.05), mosaic biopsy samples obtained by pull (n=5, R^2^ = 0.39 and p>0.05) and laser-flick (n=2, R^2^ = 1, too small sample size), aneuploid biopsy samples obtained by pull (n=12, R^2^ = 0.05 and p>0.05) and by laser-flick (n=15, R^2^ = 0.01 and p>0.05) **(E)** Graph shows % of Casp3/7+ cells for pull: euploid (green, n= 13), mosaic (brown, n=5), and aneuploid (red, n= 12); laser-flick euploid (green, n= 17), mosaic (brown, n=2) and aneuploid (red, n=15); cut-flick euploid (green, n= 16), mosaic (brown, n=8) and cut-flick aneuploid (red, n= 13), p>0.05. **(F)** Simple linear regression between percentage of Casp3/7+ cells per biopsy sample and number of laser pulses per technique and ploidy. The solid line indicates the best-fit regression line. Euploid biopsy samples obtained by pull (n=13, R^2^ = 0.12 and p>0.05) and by laser-flick (n=18, R^2^ = 0.04 and p>0.05), mosaic biopsy samples obtained by pull (n=5, R^2^ = 0.43 and p>0.05) and laser-flick (n=2, R^2^ = 1, too small sample size), aneuploid biopsy samples obtained by pull (n=12, R^2^ = 0.09 and p>0.05) and by laser-flick (n=15, R^2^ = 0.006 and p>0.05). **(G)** Graph shows % of PI+ cells for pull: euploid (green, n= 12), mosaic (brown, n=5) and aneuploid (red, n= 12); laser-flick euploid (green, n= 17), mosaic (brown, n=2) and aneuploid (red, n=15); cut-flick euploid (green, n= 16), mosaic (brown, n=7) and cut-flick aneuploid (red, n= 13), p>0.05 **(H)** Simple linear regression between percentage of PI+ cells and number of laser pulses per technique, divided in euploid and aneuploid biopsy samples. The solid line indicates the best-fit regression line. Euploid biopsy samples obtained by pull (n=12, R^2^ = 0.06 and p **>0.05**) and by laser-flick (n=18, R^2^ = 0.07 and p>0.05), mosaic biopsy samples obtained by pull (n=5, R^2^ = 0.32 and p>0.05) and laser-flick (n=2, R^2^ = 1, sample size too small); aneuploid biopsy samples obtained by pull (n=12, R^2^ = 0.006 and p>0.05) and by laser-flick (n=14, R^2^ = 0.015 and p>0.05).

**Supplementary Figure S4.**
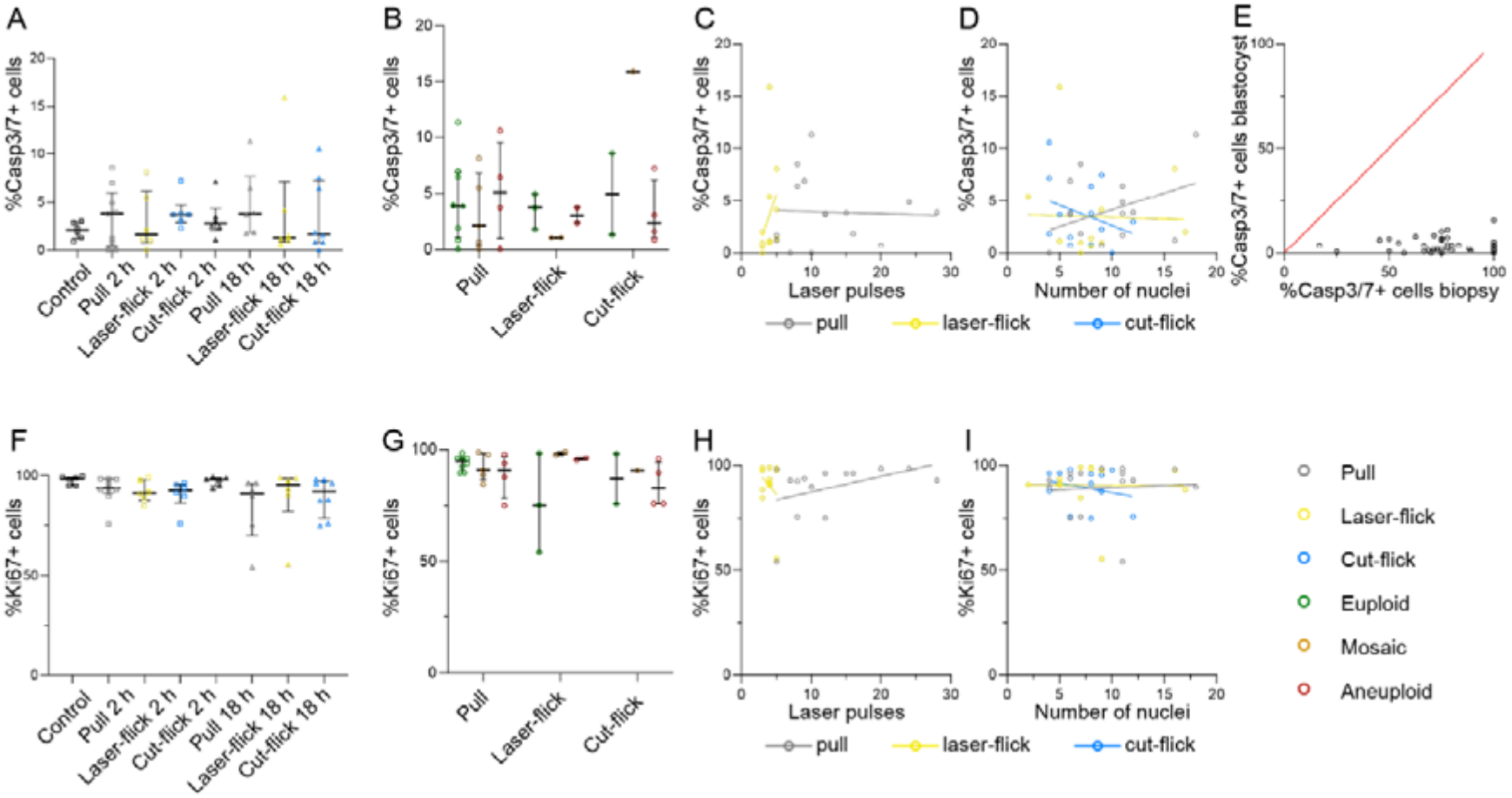
Detailed analysis of proliferation and apoptosis in human blastocysts following trophectoderm biopsy per technique, recovery period and ploidy: update. In each graph, the dots represent a single blastocyst and unless stated otherwise Kruskal-Wallis was performed followed by Dunn’s multiple comparison test as statistical test and data is shown as median with interquartile range. Three biopsy techniques: pull (grey), laser-flick (yellow) and cut-flick (blue). **(A)** Percentage Casp3/7+ cells for control non-biopsied blastocysts (n=12) and per technique and recovery time (pull 2 h n=9, pull 18 h n=6, laser-flick 2 h n=6, laser-flick 18 h n=6, cut-flick 2 h n=6 and cut-flick 18 h n=8), p>0.05. **(B)** Percentage Casp3/7+ cells for pull euploid (green, n=8), mosaic (brown, n=3), aneuploid (red, n=2); laser-flick euploid (n=5), mosaic (brown, n=2), aneuploid (red, n=1); cut-flick euploid (green, n=4), mosaic (brown, n=2) and aneuploid (red, n=4), p>0.05 **(C)** Simple linear regression between % of casp3/7+ cells and laser pulses per technique. The solid line indicates the best-fit regression line. Pull (grey, n=15, R^2^ = 0.0016 and p= 0.88) and Laser-flick (yellow, n=16, R^2^ = 0.0013 and p= 0.28). **(D)** Simple linear regression between percentages of casp3/7+ cells and number of nuclei per corresponding biopsy sample per technique. The solid line indicates the best-fit regression line. Pull (grey, n=15, R^2^ = 0.16 and p= 0.13), laser-flick (yellow, n=12, R^2^ = 0.001 and p= 0.92) and cut-flick (blue, n=14, R^2^ = 0.096 and p= 0.28). **(E)** Percentage of Casp3/7+ cells per blastocyst versus percentage of Casp3/7+cells per corresponding TE biopsy (n=41). Red line indicates where values would be if the values matched. **(F)** Percentage Ki67+ cells for control blastocysts (n=12) and per technique and recovery time (pull 2h n=9, pull 18h n=6, laser-flick 2h n=6, laser-flick 18h n=6, cut-flick 2h n=6 and cut-flick 18h n=8), p>0.05. **(G)** Percentage Ki67+ cells for pull: euploid (green, n=8), mosaic (brown, n=3) and aneuploid (red, n=2); laser-flick: euploid (green, n=5), mosaic (brown, n=2) and - aneuploid (red, n=1); cut-flick: euploid (green, n=4) mosaic (brown, n=2) and aneuploid (red, n=4), p>0.05. **(H)** Simple linear regression between percentages of Ki67+ cells and laser pulses per technique. The solid line indicates the best-fit regression line. Pull (grey, n=15, R^2^ = 0.17 and p= 0.13) and laser-flick (yellow, n=16, R^2^ = 0.068 and p= 0.41). **(I)** Simple linear regression between percentage of casp3/7+ cells and number of nuclei per corresponding biopsy sample per technique. The solid line indicates the best-fit regression line. Pull (grey, n=15, R^2^ = 0.0045 and p= 0.81), laser-flick (yellow, n=12, R^2^ = 0.00014 and p= 0.97) and cut-flick (blue, n=14, R^2^ = 0.070 and p= 0.36). **(J)** Percentage Casp3/7+ cells for control blastocysts (n=6), single biopsied blastocysts (n=47) and double biopsied blastocysts (n=18). Kruskal-Wallis with Dunn’s multiple comparison was performed (single vs double biopsied blastocyst **Adjusted p=0.0025). Data is represented as median ± interquartile range.

## Notes

### Competing Interest Statement

The authors have declared no competing interest.

## References

1. Aluko, A., Vaughan, D. A., Modest, A. M., Penzias, A. S., Hacker, M. R., Thornton, K., & Sakkas, D. (2021). Multiple cryopreservation–warming cycles, coupled with blastocyst biopsy, negatively affect IVF outcomes. Reproductive BioMedicine Online, 42(3), 572–578. 10.1016/J.RBMO.2020.11.019

2. Bickendorf, K., Qi, F., Peirce, K., Wang, R., Natalwala, J., Chapple, V., & Liu, Y. (2024). Impacts of double biopsy and double vitrification on the clinical outcomes following euploid blastocyst transfer: a systematic review and meta-analysis. *Human Reproduction (Oxford*, England), 39(12), 2674–2684. 10.1093/HUMREP/DEAE235

3. Bradley, C. K., Livingstone, M., Traversa, M. V., & McArthur, S. J. (2017). Impact of multiple blastocyst biopsy and vitrification-warming procedures on pregnancy outcomes. Fertility and Sterility, 108(6), 999–1006. 10.1016/J.FERTNSTERT.2017.09.013

4. Capalbo, A., Rienzi, L., Cimadomo, D., Maggiulli, R., Elliott, T., Wright, G., Nagy, Z. P., & Ubaldi, F. M. (2014). Correlation between standard blastocyst morphology, euploidy and implantation: An observational study in two centers involving 956 screened blastocysts. Human Reproduction, 29(6), 1173–1181. 10.1093/HUMREP/DEU033

5. Capalbo, A., Ubaldi, F. M., Cimadomo, D., Maggiulli, R., Patassini, C., Dusi, L., Sanges, F., Buffo, L., Venturella, R., & Rienzi, L. (2016). Consistent and reproducible outcomes of blastocyst biopsy and aneuploidy screening across different biopsy practitioners: a multicentre study involving 2586 embryo biopsies. Human Reproduction, 31(1), 199–208. 10.1093/HUMREP/DEV294

6. Chatzimeletiou, K., Morrison, E. E., Panagiotidis, Y., Vanderzwalmen, P., Prapas, N., Prapas, Y., Tarlatzis, B. C., & Handyside, A. H. (2012). Cytoskeletal analysis of human blastocysts by confocal laser scanning microscopy following vitrification. Human Reproduction, 27(1), 106–113. 10.1093/HUMREP/DER344

7. Chavli, E. A., Klaasen, S. J., Van Opstal, D., Laven, J. S. E., Kops, G. J. P. L., & Baart, E. B. (2026). Single-cell DNA sequencing reveals a high incidence of chromosomal abnormalities in human blastocysts. The Journal of Clinical Investigation, 134(6). 10.1172/JCI174483

8. Chen, J., Jia, L., Li, T., Guo, Y., He, S., Zhang, Z., Su, W., Zhang, S., & Fang, C. (2021). Diagnostic efficiency of blastocyst culture medium in noninvasive preimplantation genetic testing. F&S Reports, 2(1), 88–94. 10.1016/J.XFRE.2020.09.004

9. Cimadomo, D., Rienzi, L., Romanelli, V., Alviggi, E., Levi-Setti, P. E., Albani, E., Dusi, L., Papini, L., Livi, C., Benini, F., Smeraldi, A., Patassini, C., Ubaldi, F. M., & Capalbo, A. (2018). Inconclusive chromosomal assessment after blastocyst biopsy: prevalence, causative factors and outcomes after re-biopsy and re-vitrification. A multicenter experience. *Human Reproduction (Oxford*, England), 33(10), 1839–1846. 10.1093/HUMREP/DEY282

10. Coll, L., Parriego, M., Carrasco, B., Rodríguez, I., Boada, M., Coroleu, B., Polyzos, N. P., Vidal, F., & Veiga, A. (2022). The effect of trophectoderm biopsy technique and sample handling on artefactual mosaicism. Journal of Assisted Reproduction and Genetics, 39(6), 1333. 10.1007/S10815-022-02453-9

11. Currie, C. E., Ford, E., Benham Whyte, L., Taylor, D. M., Mihalas, B. P., Erent, M., Marston, A. L., Hartshorne, G. M., & McAinsh, A. D. (2022). The first mitotic division of human embryos is highly error prone. Nature Communications 2022 13:1, 13(1), 6755-. 10.1038/s41467-022-34294-6

12. De Rycke, M., Capalbo, A., Coonen, E., Coticchio, G., Fiorentino, F., Goossens, V., McHeik, S., Rubio, C., Sermon, K., Sfontouris, I., Spits, C., Vermeesch, J. R., Vermeulen, N., Wells, D., Zambelli, F., & Kakourou, G. (2022). ESHRE survey results and good practice recommendations on managing chromosomal mosaicism. Human Reproduction Open, 2022(4), hoac044. 10.1093/HROPEN/HOAC044

13. De Vos, A., & De Munck, N. (2025). Trophectoderm Biopsy: Present State of the Art. Genes, 16(2). 10.3390/GENES16020134

14. De Vos, A., Van Landuyt, L., De Rycke, M., Verdyck, P., Verheyen, G., Buysse, A., Belva, F., Keymolen, K., Tournaye, H., & Verpoest, W. (2020). Multiple vitrification-warming and biopsy procedures on human embryos: Clinical outcome and neonatal follow-up of children. Human Reproduction, 35(11), 2488–2496. 10.1093/HUMREP/DEAA236

15. Denais, C. M., Gilbert, R. M., Isermann, P., McGregor, A. L., Te Lindert, M., Weigelin, B., Davidson, P. M., Friedl, P., Wolf, K., & Lammerding, J. (2016). Nuclear envelope rupture and repair during cancer cell migration. Science, 352(6283), 353–358. 10.1126/SCIENCE.AAD7297;SUBPAGE:STRING:FULL

16. Dokras, A., Sargent, I. L., Ross, C., Gardner, R. L., & Barlow, D. H. (1990). Trophectoderm biopsy in human blastocysts. Human Reproduction, 5(7), 821–825. 10.1093/OXFORDJOURNALS.HUMREP.A137191

17. Domingo-Muelas, A., Skory, R. M., Moverley, A. A., Ardestani, G., Pomp, O., Rubio, C., Tetlak, P., Hernandez, B., Rhon-Calderon, E. A., Navarro-Sánchez, L., García-Pascual, C. M., Bissiere, S., Bartolomei, M. S., Sakkas, D., Simón, C., & Plachta, N. (2023). Human embryo live imaging reveals nuclear DNA shedding during blastocyst expansion and biopsy. Cell, 186(15), 3166–3181.e18. 10.1016/j.cell.2023.06.003

18. Gardner, D. K., & Schoolcraft, W. B. (1999). In Vitro Culture of Human Blastocysts. In R. Jansen & D. Mortimer (Eds.), Towards Reproductive Certainty: Infertility and Genetics Beyond 1999 (pp. 378–388). Parthenon Publishing Group.

19. Germond, M., Nocera, D., Senn, A., Rink, K., Delacretaz, G., & Fakan, S. (1995). Microdissection of mouse and human zona pellucida using a 1.48-μm diode laser beam: Efficacy and safety of the procedure. Fertility and Sterility, 64(3), 604–611. 10.1016/s0015-0282(16)57800-5

20. Guarneri, C., Reschini, M., Pinna, M., Perego, L., Sanzani, E., Somigliana, E., Sorrentino, U., Cassina, M., Zuccarello, D., & Ciaffaglione, M. (2024). The impact of a second embryo biopsy for preimplantation genetic testing for monogenic diseases (PGT-M) with inconclusive results on pregnancy potential: results from a matched case–control study. Journal of Assisted Reproduction and Genetics 2024 41:5, 41(5), 1173–1179. 10.1007/S10815-024-03078-W

21. Guzman, L., Nuñez, D., López, R., Inoue, N., Portella, J., Vizcarra, F., Noriega-Portella, L., Noriega-Hoces, L., & Munné, S. (2019). The number of biopsied trophectoderm cells may affect pregnancy outcomes. Journal of Assisted Reproduction and Genetics, 36(1), 145–151. 10.1007/S10815-018-1331-1

22. Handyside, A. H., Penketh, R. J. A., Winston, R. M. L., Pattinson, J. K., Delhanty, J. D. A., & Tuddenham, E. G. D. (1989). BIOPSY OF HUMAN PREIMPLANTATION EMBRYOS AND SEXING BY DNA AMPLIFICATION. The Lancet, 333(8634), 347–349. 10.1016/S0140-6736(89)91723-6

23. Hou, W., Shi, G., Ma, Y., Liu, Y., Lu, M., Fan, X., & Sun, Y. (2021). Impact of preimplantation genetic testing on obstetric and neonatal outcomes: a systematic review and meta-analysis. Fertility and Sterility, 116(4), 990–1000. 10.1016/J.FERTNSTERT.2021.06.040

24. Kim, J., Tao, X., Cheng, M., Steward, A., Guo, V., Zhan, Y., Scott, R. T., & Jalas, C. (2022). The concordance rates of an initial trophectoderm biopsy with the rest of the embryo using PGTseq, a targeted next-generation sequencing platform for preimplantation genetic testing-aneuploidy. Fertility and Sterility, 117(2), 315–323. 10.1016/J.FERTNSTERT.2021.10.011

25. Kokkali, G., Coticchio, G., Bronet, F., Celebi, C., Cimadomo, D., Goossens, V., Liss, J., Nunes, S., Sfontouris, I., Vermeulen, N., Zakharova, E., & De Rycke, M. (2020). ESHRE PGT Consortium and SIG Embryology good practice recommendations for polar body and embryo biopsy for PGT. Human Reproduction Open, 2020(3). 10.1093/HROPEN/HOAA020

26. Kuo, Y., Zhu, X., Guo, Q., Wang, Y., Guan, S., Liu, P., Li, R., Yan, Z., Yan, L., & Qiao, J. (2023). A novel embryo biopsy morphological analysis and genetic integrality criterion system significantly improves the outcome of preimplantation genetic testing. Journal of Assisted Reproduction and Genetics, 40(11), 2659–2668. 10.1007/S10815-023-02924-7

27. Lawrenz, B., El Khatib, I., Liñán, A., Bayram, A., Arnanz, A., Chopra, R., De Munck, N., & Fatemi, H. M. (2019). The clinicianś dilemma with mosaicism-an insight from inner cell mass biopsies. *Human Reproduction (Oxford*, England), 34(6), 998–1010. 10.1093/HUMREP/DEZ055

28. Lensen, S., Cedars, M. I., & Mastenbroek, S. (2025). From innovation to practice: evaluating the evidence for preimplantation genetic testing for aneuploidy. Fertility and Sterility, 124(5), 870–877. 10.1016/J.FERTNSTERT.2025.05.152

29. Li Piani, L., Petrone, P., Brutto, M., De Vos, A., Van Der Kelen, A., Vaiarelli, A., Rienzi, L., Conforti, A., Cimadomo, D., & Verpoest, W. (2025). A systematic review and meta-analysis of double trophectoderm biopsy and/or cryopreservation in PGT: balancing the need for a diagnosis against the risk of harm. Human Reproduction Update, 31(2), 102–115. 10.1093/HUMUPD/DMAE031

30. Lundin, K., Bentzen, J. G., Bozdag, G., Ebner, T., Harper, J., Le Clef, N., Moffett, A., Norcross, S., Polyzos, N. P., Rautakallio-Hokkanen, S., Sfontouris, I., Sermon, K., Vermeulen, N., & Pinborg, A. (2023). Good practice recommendations on add-ons in reproductive medicine. Human Reproduction, 38(11), 2062–2104. 10.1093/HUMREP/DEAD184

31. Martín, Á., Mercader, A., Beltrán, D., Mifsud, A., Ortega-Jaén, M. N. D., de los Santos, M. J., & Pardiñas, M. L. (2024). Trophectoderm cells of human mosaic embryos display increased apoptotic levels and impaired differentiation capacity: a molecular clue regarding their reproductive fate? Human Reproduction, 39(4), 709–723. 10.1093/HUMREP/DEAE009

32. Mastenbroek, S., de Wert, G., & Adashi, E. Y. (2021). The Imperative of Responsible Innovation in Reproductive Medicine. New England Journal of Medicine, 385(22), 2096–2100. 10.1056/NEJMSB2101718;CTYPE:STRING:JOURNAL

33. McArthur, S. J., Leigh, D., Marshall, J. T., De Boer, K. A., & Jansen, R. P. S. (2005a). Pregnancies and live births after trophectoderm biopsy and preimplantation genetic testing of human blastocysts. Fertility and Sterility, 84(6), 1628–1636. 10.1016/j.fertnstert.2005.05.063

34. McArthur, S. J., Leigh, D., Marshall, J. T., De Boer, K. A., & Jansen, R. P. S. (2005b). Pregnancies and live births after trophectoderm biopsy and preimplantation genetic testing of human blastocysts. Fertility and Sterility, 84(6), 1628–1636. 10.1016/J.FERTNSTERT.2005.05.063

35. Munné, S., Kaplan, B., Frattarelli, J. L., Child, T., Nakhuda, G., Shamma, F. N., Silverberg, K., Kalista, T., Handyside, A. H., Katz-Jaffe, M., Wells, D., Gordon, T., Stock-Myer, S., Willman, S., Acacio, B., Lavery, S., Carby, A., Boostanfar, R., Forman, R., … Alfarawati, S. (2019). Preimplantation genetic testing for aneuploidy versus morphology as selection criteria for single frozen-thawed embryo transfer in good-prognosis patients: a multicenter randomized clinical trial. Fertility and Sterility, 112(6), 1071–1079.e7. 10.1016/J.FERTNSTERT.2019.07.1346

36. Navratil, R., Horak, J., Hornak, M., Kubicek, D., Balcova, M., Tauwinklova, G., Travnik, P., & Vesela, K. (2020). Concordance of various chromosomal errors among different parts of the embryo and the value of re-biopsy in embryos with segmental aneuploidies. Molecular Human Reproduction, 26(4), 269–276. 10.1093/MOLEHR/GAAA012

37. Neal, S. A., Franasiak, J. M., Forman, E. J., Werner, M. D., Morin, S. J., Tao, X., Treff, N. R., & Scott, R. T. (2017). High relative deoxyribonucleic acid content of trophectoderm biopsy adversely affects pregnancy outcomes. Fertility and Sterility, 107(3), 731–736.e1. 10.1016/J.FERTNSTERT.2016.11.013

38. Nohales, M., Coello, A., Martin, A., Insua, F., Meseguer, M., & de los Santos, M. J. (2023). Should embryo rebiopsy be considered a regular strategy to increase the number of embryos available for transfer? Journal of Assisted Reproduction and Genetics, 40(8), 1905–1913. 10.1007/S10815-023-02875-Z

39. Panagaki, D., Croft, J. T., Keuenhof, K., Berglund, L. L., Andersson, S., Kohler, V., Büttner, S., Tamás, M. J., Nyström, T., Neutze, R., & Höög, J. L. (2021). Nuclear envelope budding is a response to cellular stress. Proceedings of the National Academy of Sciences of the United States of America, 118(30), e2020997118. 10.1073/PNAS.2020997118;REQUESTEDJOURNAL:JOURNAL:PNAS;ISSUE:ISSUE:DOI

40. Popovic, M., Dheedene, A., Christodoulou, C., Taelman, J., Dhaenens, L., Van Nieuwerburgh, F., Deforce, D., Van Den Abbeel, E., De Sutter, P., Menten, B., & Heindryckx, B. (2018). Chromosomal mosaicism in human blastocysts: the ultimate challenge of preimplantation genetic testing? Human Reproduction, 33(7), 1342–1354. 10.1093/HUMREP/DEY106

41. Regin, M., Lei, Y., Couvreu De Deckersberg, E., Janssens, C., Huyghebaert, A., Guns, Y., Verdyck, P., Verheyen, G., Van de Velde, H., & Sermon, K. (2024). Complex aneuploidy triggers autophagy and p53-mediated apoptosis and impairs the second lineage segregation in human preimplantation embryos. Elife, 12, RP88916.

42. Rubio, C., Bellver, J., Rodrigo, L., Castillón, G., Guillén, A., Vidal, C., Giles, J., Ferrando, M., Cabanillas, S., Remohí, J., Pellicer, A., & Simón, C. (2017). In vitro fertilization with preimplantation genetic diagnosis for aneuploidies in advanced maternal age: a randomized, controlled study. Fertility and Sterility, 107(5), 1122–1129. 10.1016/J.FERTNSTERT.2017.03.011

43. Rubio, C., Rienzi, L., Navarro-Sánchez, L., Cimadomo, D., García-Pascual, C. M., Albricci, L., Soscia, D., Valbuena, D., Capalbo, A., Ubaldi, F., & Simón, C. (2019). Embryonic cell-free DNA versus trophectoderm biopsy for aneuploidy testing: concordance rate and clinical implications. Fertility and Sterility, 112(3), 510–519. 10.1016/J.FERTNSTERT.2019.04.038

44. Sachdev, N. M., McCulloh, D. H., Kramer, Y., Keefe, D., & Grifo, J. A. (2020). The reproducibility of trophectoderm biopsies in euploid, aneuploid, and mosaic embryos using independently verified next-generation sequencing (NGS): a pilot study. Journal of Assisted Reproduction and Genetics 2020 37:3, 37(3), 559–571. 10.1007/S10815-020-01720-X

45. Scott, R. T., Upham, K. M., Forman, E. J., Zhao, T., & Treff, N. R. (2013). Cleavage-stage biopsy significantly impairs human embryonic implantation potential while blastocyst biopsy does not: A randomized and paired clinical trial. Fertility and Sterility, 100(3), 624–630. 10.1016/j.fertnstert.2013.04.039

46. Shan, G., Abdalla, K., Liu, H., Dai, C., Tan, J., Law, J., Steinberg, C., Li, A., Kuznyetsova, I., Zhang, Z., Librach, C., & Sun, Y. (2024). Non-invasively predicting euploidy in human blastocysts via quantitative 3D morphology measurement: a retrospective cohort study. Reproductive Biology and Endocrinology 2024 22:1, 22(1), 132-. 10.1186/S12958-024-01302-X

47. Spinella, F., Bronet, F., Carvalho, F., Coonen, E., De Rycke, M., Rubio, C., Goossens, V., & Van Montfoort, A. (2023). ESHRE PGT Consortium data collection XXI: PGT analyses in 2018. Human Reproduction Open, 2023(2). 10.1093/HROPEN/HOAD010

48. Taylor, T. H., Gilchrist, J. W., Hallowell, S. V., Hanshew, K. K., Orris, J. J., Glassner, M. J., & Wininger, J. D. (2010). The effects of different laser pulse lengths on the embryo biopsy procedure and embryo development to the blastocyst stage. Journal of Assisted Reproduction and Genetics 2010 27:11, 27(11), 663–667. 10.1007/S10815-010-9461-0

49. Theodorou, E., Chronopoulou, E., Ozturk, O., Brunetti, X., Serhal, P., & Ben-Nagi, J. (2024). Impact of double trophectoderm biopsy on reproductive outcomes following single euploid blastocyst transfer. European Journal of Obstetrics & Gynecology and Reproductive Biology, 298, 35–40. 10.1016/J.EJOGRB.2024.04.033

50. Vanderhoff, A., Lanes, A., Go, K., Dobson, L., Ginsburg, E., Patel, J., & Srouji, S. S. (2024). Multiple embryo manipulations in PGT-A cycles may result in inferior clinical outcomes. Reproductive BioMedicine Online, 48(2). 10.1016/J.RBMO.2023.103619

51. Vázquez-Diez, C., & Fitzharris, G. (2018). Causes and consequences of chromosome segregation error in preimplantation embryos. Reproduction, 155(1), R63–R76. 10.1530/REP-17-0569

52. Veiga, A., Sandalinas, M., Benkhalifa, M., Boada, M., Carrera, M., Santaló, J., Barri, P. N., & Ménézo, Y. (1997). Laser blastocyst biopsy for preimplantation diagnosis in the human. Zygote, 5(4), 351–354. 10.1017/S0967199400003920

53. Verdyck, P., Berckmoes, V., Fernandez Gallardo, E., Keymolen, K., Olsen, C., & De Rycke, M. (2025). APCAD Part 2: A Novel Method for Detection of Meiotic Aneuploidy in Preimplantation Embryos. Genes 2025, Vol. 16, Page 115, 16(2), 115. 10.3390/GENES16020115

54. Verdyck, P., Berckmoes, V., Van Laere, S., Keymolen, K., Olsen, C., & De Rycke, M. (2022). Analysis of parental contribution for aneuploidy detection (APCAD): a novel method to detect aneuploidy and mosaicism in preimplantation embryos. Reproductive BioMedicine Online, 44(3), 459–468. 10.1016/J.RBMO.2021.10.023

55. Verpoest, W., Staessen, C., Bossuyt, P. M., Goossens, V., Altarescu, G., Bonduelle, M., Devesa, M., Eldar-Geva, T., Gianaroli, L., Griesinger, G., Kakourou, G., Kokkali, G., Liebenthron, J., Magli, M. C., Parriego, M., Schmutzler, A. G., Tobler, M., Van Der Ven, K., Geraedts, J., & Sermon, K. (2018). Preimplantation genetic testing for aneuploidy by microarray analysis of polar bodies in advanced maternal age: a randomized clinical trial. Human Reproduction, 33(9), 1767–1776. 10.1093/HUMREP/DEY262

56. Victor, A. R., Griffin, D. K., Brake, A. J., Tyndall, J. C., Murphy, A. E., Lepkowsky, L. T., Lal, A., Zouves, C. G., Barnes, F. L., McCoy, R. C., & Viotti, M. (2019). Assessment of aneuploidy concordance between clinical trophectoderm biopsy and blastocyst. Human Reproduction, 34(1), 181–192. 10.1093/HUMREP/DEY327

57. Victor, A. R., Tyndall, J. C., Brake, A. J., Lepkowsky, L. T., Murphy, A. E., Griffin, D. K., McCoy, R. C., Barnes, F. L., Zouves, C. G., & Viotti, M. (2019). One hundred mosaic embryos transferred prospectively in a single clinic: exploring when and why they result in healthy pregnancies. Fertility and Sterility, 111(2), 280–293. 10.1016/J.FERTNSTERT.2018.10.019

58. Victor, A., Viotti, M., Barnes, F., Brake, A., Zouves, C., & Griffin, D. (2018). The effects of laser manipulation on biopsy karyotype in PGS. Reproductive BioMedicine Online, 36, e29. 10.1016/j.rbmo.2017.10.070

59. Wang, S., Leng, L., Wang, Q., Gu, Y., Li, J., An, Y., Deng, Q., Xie, P., Cheng, C., Chen, X., Zhou, Q., Lu, J., Chen, F., Liu, L., Yang, H., Wang, J., Xu, X., Hou, Y., Gong, F., … Lin, G. (2024). A single-cell transcriptome atlas of human euploid and aneuploid blastocysts. Nature Genetics 2024 56:7, 56(7), 1468–1481. 10.1038/s41588-024-01788-6

60. Wilkinson, J., Goodman, L. R., Hill, M. J., Seli, E., & Forman, E. J. (2025). Design and analysis of randomized clinical trials of embryo diagnostics: phase 3. Fertility and Sterility, 124(5), 849–859. 10.1016/J.FERTNSTERT.2025.07.017

61. Xiong, S., Liu, W., Wang, J., Liu, J., Gao, Y., Wu, L., Zhu, J., Hao, X., Li, J., Liu, D., Han, W., & Huang, G. (2021). Trophectoderm biopsy protocols may impact the rate of mosaic blastocysts in cycles with pre-implantation genetic testing for aneuploidy. Journal of Assisted Reproduction and Genetics, 38(5), 1153–1162. 10.1007/S10815-021-02137-W

62. Xue, S., Gao, Y., Wang, R., Yang, D., Peng, Q., & Li, D. (2023). An innovative design for trophectoderm biopsy without laser pulses: a step-by-step demonstration. Fertility and Sterility, 120(5), 1076–1078. 10.1016/J.FERTNSTERT.2023.07.010

63. Yan, J., Qin, Y., Zhao, H., Sun, Y., Gong, F., Li, R., Sun, X., Ling, X., Li, H., Hao, C., Tan, J., Yang, J., Zhu, Y., Liu, F., Chen, D., Wei, D., Lu, J., Ni, T., Zhou, W., … Chen, Z.-J. (2021). Live Birth with or without Preimplantation Genetic Testing for Aneuploidy. New England Journal of Medicine, 385(22), 2047–2058. 10.1056/NEJMOA2103613;WGROUP:STRING:MMS

64. Yang, H., Yang, D., Zhu, Q., Wang, K., Zhang, C., Chen, B., Zou, W., Hao, Y., Ding, D., Yu, Z., Ji, D., Chen, D., Cao, Y., Zou, H., & Zhang, Z. (2022). Application of Two Blastocyst Biopsy Strategies in Preimplantation Genetic Testing Treatment and Assessment of Their Effects. Frontiers in Endocrinology, 13. 10.3389/FENDO.2022.852620

65. Zhang, S., Luo, K., Cheng, D., Tan, Y., Lu, C., He, H., Gu, Y., Lu, G., Gong, F., & Lin, G. (2016). Number of biopsied trophectoderm cells is likely to affect the implantation potential of blastocysts with poor trophectoderm quality. Fertility and Sterility, 105(5), 1222–1227.e4. 10.1016/J.FERTNSTERT.2016.01.011

66. Zhao, H., Tao, W., Li, M., Liu, H., Wu, K., & Ma, S. (2019). Comparison of two protocols of blastocyst biopsy submitted to preimplantation genetic testing for aneuploidies: a randomized controlled trial. Archives of Gynecology and Obstetrics, 299(5), 1487–1493. 10.1007/S00404-019-05084-1

